# An intrinsically disordered molecular switch controls SRC self-association, oncogenic signaling, and therapeutic vulnerability

**DOI:** 10.64898/2026.12.07.771836

**Authors:** Katyana Seba, Yvan Boublik, Elise Fourgous, Alejandro Fernández, Morgan Maillard, May Yassine, Zouheir Houhou, Perrine Guenneau, Guillaume Seuzaret, Audrey Sirvent, Daniel Bouvard, Jacques Colinge, Olivier Destaing, Miquel Pons, Serge Roche

## Abstract

SRC is a major oncogenic kinase, yet therapeutic strategies targeting its catalytic activity have shown limited clinical benefit in solid tumors. Here, we identify a non-catalytic regulatory mechanism by which the intrinsically disordered Unique Domain (UD) regulates SRC oncogenic signaling. Using deep mutational scanning coupled with functional screening in colorectal cancer (CRC) cells, we identify two conserved regulatory regions within the UD that exert opposing effects on SRC transforming activity. Mechanistically, these regions regulate SRC self-association at the membrane without affecting its intrinsic kinase activity. Notably, enhanced SRC self-association promotes selective phosphorylation of adhesion-associated receptor tyrosine kinases, thereby amplifying oncogenic signaling. Optogenetic analyses further demonstrate that the UD regulates the signaling competence of SRC clusters at adhesion sites, promoting invadosome formation and cell invasion. Finally, we identify the clinically approved drug eltrombopag as a pharmacological inhibitor of this UD-dependent regulatory mechanism. Eltrombopag disrupts SRC self-association and attenuates phospho-signaling, suppressing CRC stemness, invasion, and tumor-initiating capacity independently of catalytic SRC inhibition. Together, these findings establish the intrinsically disordered SRC-UD as a central regulator of SRC oncogenic signaling and uncover a therapeutically actionable vulnerability that broadens current strategies for targeting SRC-driven cancers.

## 1. INTRODUCTION

The non-receptor tyrosine kinase SRC is a master regulator of cellular signaling that controls proliferation, survival, migration, adhesion, and invasion ^[1]^. Aberrant SRC signaling has been implicated in the initiation and progression of numerous human cancers ^[2,3]^, including colorectal cancer (CRC) ^[2,4,5]^, where elevated SRC activity has been associated with tumor progression, metastatic dissemination, and poor clinical outcome ^[2,6,7]^. Activating mutations in SRC have been reported in a small subset of advanced colorectal cancers (CRC) ^[8]^. Instead, aberrant SRC activity and oncogenic signaling frequently arise from deregulated upstream signaling pathways ^[9]^ or disruption of negative regulatory mechanisms ^[2,10–12]^, establishing SRC as an attractive therapeutic target ^[2–4]^. Over the past decades, therapeutic efforts have focused on ATP-competitive SRC inhibitors. Despite promising preclinical activity, inhibitors such as dasatinib, saracatinib, and bosutinib have shown limited clinical benefit in solid tumors ^[13–16]^. This might be due to inadequate patient selection, incomplete target inhibition, dose-limiting toxicity, and the challenges of selectively targeting the highly conserved ATP-binding pocket shared by many kinases. These findings underscore the need for alternative therapeutic strategies targeting non-ATP-binding sites, regulatory domains, or protein interactions that govern SRC oncogenic functions ^[17]^.

SRC activity is classically regulated through an intramolecular conformational switch involving interactions of the SH2 domain with the phosphorylated C-terminal regulatory tyrosine and of the SH3 domain with the SH2–kinase linker ^[18]^. This mechanism controls the transition between inactive and active conformations and has served as the foundation of our current understanding of SRC regulation. However, this structural model does not fully explain how activated SRC selectively engages signaling networks at cellular membranes or achieves signaling specificity in different physiological and pathological contexts. Accumulating evidence suggests that the assembly of signaling proteins into biomolecular condensates contributes to the spatial organization and amplification of receptor tyrosine kinase (RTK) signaling ^[19–22]^. However, the requirement for condensate formation has recently been challenged by findings demonstrating that low-order assemblies of oncogenic RTK fusions can sustain signaling independently of mesoscale condensation ^[23]^. In this context, SRC self-association has emerged as an additional layer of regulation, although its molecular determinants and functional contribution to oncogenic signaling remain incompletely understood ^[24–29]^.

A distinctive feature of SRC family kinases is the presence of the Unique Domain (UD), an intrinsically disordered region (IDR) located between the membrane-anchoring SH4 domain and the folded SH3 domain ^[30]^. Unlike the highly conserved catalytic and interaction domains, the UD exhibits substantial sequence divergence among SRC family members while retaining evolutionarily conserved sequence features, suggesting both shared and kinase-specific regulatory functions ^[31,32]^. IDRs are increasingly recognized as versatile regulatory modules capable of mediating transient molecular interactions, allosteric regulation, biomolecular condensation, and membrane organization ^[33,34]^. In SRC, biophysical studies have revealed extensive conformational plasticity and dynamic intramolecular “fuzzy” interactions involving the UD and the adjacent SH3 domain, which shape the conformational landscape of the N-terminal regulatory region ^[31,35]^. Within this framework, the Unique Lipid-Binding Region (ULBR) has been identified as an important determinant of lipid interactions and membrane-associated SRC regulation ^[26,32,36]^. Furthermore, the UD has been implicated in SRC dimerization ^[25,28]^. More recently, a conserved lysine cluster within the N-terminal SH4 domain has been shown to drive lipid-mediated SRC self-association and modulate its transforming capacity, highlighting the functional importance of membrane-associated SRC assemblies ^[27]^. Together, these observations support a model in which the intrinsically disordered N-terminal region of SRC operates as an integrated regulatory platform coupling membrane engagement, conformational dynamics, and self-association. However, how distinct regulatory elements are encoded within the UD, how they orchestrate SRC self-association and oncogenic signaling, and whether they can be exploited therapeutically remain poorly understood.

Here, we systematically dissected the functional role of the intrinsically disordered SRC-UD using comprehensive deep mutational scanning (DMS) ^[37]^ of single amino acid substitutions coupled with functional screening in CRC cells. We identified two conserved antagonistic regulatory elements that exert opposite effects on SRC-driven oncogenic activity and regulate SRC self-association at the membrane. Deletion mutants confirmed their respective gain- and loss-of-function roles in malignant transformation. Mechanistically, these regulatory elements control SRC self-association without affecting its intrinsic kinase activity, thereby regulating the recruitment and phosphorylation of membrane-associated substrates, including receptor tyrosine kinases (RTKs), and ultimately controlling downstream signaling and tumorigenic phenotypes. Finally, we demonstrated that pharmacological disruption of this non-catalytic regulatory mechanism using the clinically approved drug Eltrombopag suppresses CRC stemness, invasion, and tumor-initiating capacity independently of SRC catalytic inhibition. Together, these findings establish the intrinsically disordered UD as a central regulatory hub of SRC signaling and reveal a therapeutically actionable vulnerability that expands current paradigms of SRC regulation beyond kinase activity.

## 2. RESULTS

### 2.1. Functional landscape of the SRC-UD by deep mutational scanning

To dissect the contribution of the SRC-UD to SRC oncogenic activity, we generated a comprehensive DMS library (SRC-UD*) encompassing all possible single amino acid substitutions across the UD and adjacent residues in the SH4 domain (amino acids 6-86). Each residue was substituted with the remaining 19 amino acids, yielding a total of 1,539 SRC variants. The synthetic mutant library was generated in the context of wild-type SRC, thereby reflecting the molecular context found in human CRC, and cloned into a retroviral expression vector to generate a pooled viral library in which individual variants were represented at comparable frequencies (Figure 1A; Figure S1A,B, Supporting Information). To minimize cell line-specific effects, the screen was independently performed in two genetically distinct CRC cell lines, HCT116 and SW620. Consistent with our previous findings ^[12,32,38]^, a moderate (∼5-fold) increase in wild-type SRC expression was sufficient to promote cell clonogenicity ^[29,38,40]^ (Figure 1B), providing a clinically relevant model to interrogate the regulatory mechanisms controlling SRC oncogenic activity. Remarkably, quantitative analysis of variant enrichment by next-generation sequencing (NGS) (Figure 1C,D, Supplementary data 1) revealed two distinct regions with opposing regulatory activities: amino acid substitutions within the N-terminal portion of the UD (residues 20-50) were predominantly enriched, identifying a negative regulatory region whose disruption enhances SRC oncogenic activity. In contrast, mutations within the C-terminal region (residues 51-85) were consistently depleted, identifying a positive regulatory region required for full SRC transforming activity. Although only a small fraction of individual gain- and loss-of-function mutations were shared between HCT116 and SW620 cells (8% and 16%, respectively; Figure S1C, Supporting Information), the overall mutational landscape was strikingly similar, with both screens converging on the same two antagonistic regulatory regions. These findings suggest a shared regional functional organization despite cell line-specific differences in the effects of individual substitutions. Together, these findings identify the SRC-UD as a critical regulatory module containing two functional regions, termed SRC-UD-N and SRC-UD-C, with opposing contributions to SRC oncogenic activity, providing a framework for dissecting their underlying molecular mechanisms.

**Figure 1.**
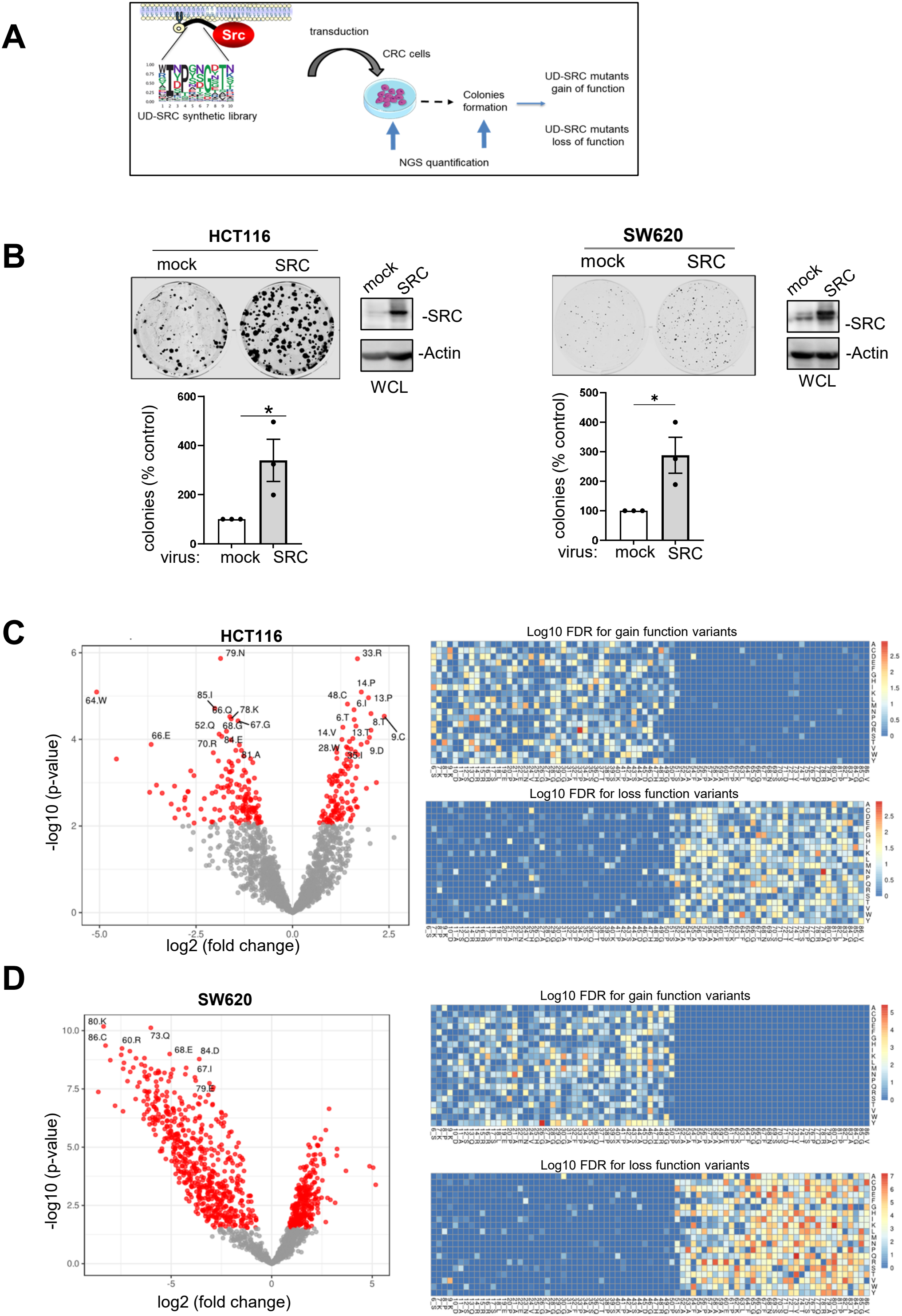
Deep mutational scanning identifies two functionally distinct regulatory regions within the SRC-UD. **(A)** Schematic representation of the SRC-UD deep mutational scanning (DMS) strategy. A library of 1,539 SRC variants encompassing all 19 possible amino acid substitutions at each position (residues 6–86) was introduced into CRC cells. Following selection based on clonogenic growth, variant abundance was quantified by next-generation sequencing (NGS) to identify gain- and loss-of-function mutations. **(B)** Effects of SRC overexpression on clonogenic growth in HCT116 and SW620 cells. Representative colony formation assays, immunoblots of whole-cell lysates (WCL) showing SRC expression and β-actin as a loading control, and quantification of colony numbers relative to the corresponding mock controls are shown. Data are presented as mean ± SEM (n = 3 independent experiments). *P < 0.05, unpaired two-tailed Student’s t-test. **(C, D)** Functional landscape of the SRC-UD in HCT116 (C) and SW620 (D) cells. Left, volcano plots showing log₂ fold changes in variant abundance versus −log₁₀ P values. Red dots indicate significant variants (FDR < 0.05). Right, heatmaps showing −log₁₀ FDR values for gain-of-function (upper) and loss-of-function (lower) variants across the SRC-UD sequence.

### 2.2. Two extended regulatory regions of the SRC-UD exert opposing effects on oncogenic activity

To validate the mechanism of the extended regulatory regions in the UD revealed by the DMS screen, we assessed the impact of deleting the N- and C-terminal regulatory regions of the SRC-UD (Figure 2A) on SRC oncogenic activity in CRC cells. Sequence conservation analysis of the SRC N-terminus across vertebrates indicated that the SH4 domain extends to approximately residue 25, followed by a short five-amino-acid spacer ^[32]^. To avoid disrupting the SH4 membrane-targeting region ^[27]^, we therefore refined the N-terminal deletion to residues 30–51 (SRC-ΔN). Notably, this more restricted deletion conferred an even stronger oncogenic phenotype than the broader Δ19-51 deletion (Figure S2A,B, Supporting Information), suggesting that residues 10-29 that are part of, or closer to, the SH4 domain, either have a minor role in the inhibitory activity or may participate in additional mechanism(s) partially counterbalancing the effect of deleting the core regulatory region. For the SRC-UD-C regulatory region, we generated a deletion encompassing residues 51-85 (SRC-ΔC), corresponding to the entire region identified by the DMS analysis as being required for full SRC oncogenic activity. Consistent with the DMS results, SRC-ΔN markedly enhanced clonogenic growth compared with wild-type SRC, increasing both colony number and colony size, whereas SRC-ΔC significantly impaired SRC-mediated transformation (Figure 2B,C). Immunoblot analysis showed that neither deletion affected SRC protein expression, excluding altered protein stability as the cause of the observed phenotypes (Figure 2D). Together, these results validate the DMS findings and establish the SRC-UD as an extended regulatory module that controls SRC transforming activity.

**Figure 2.**
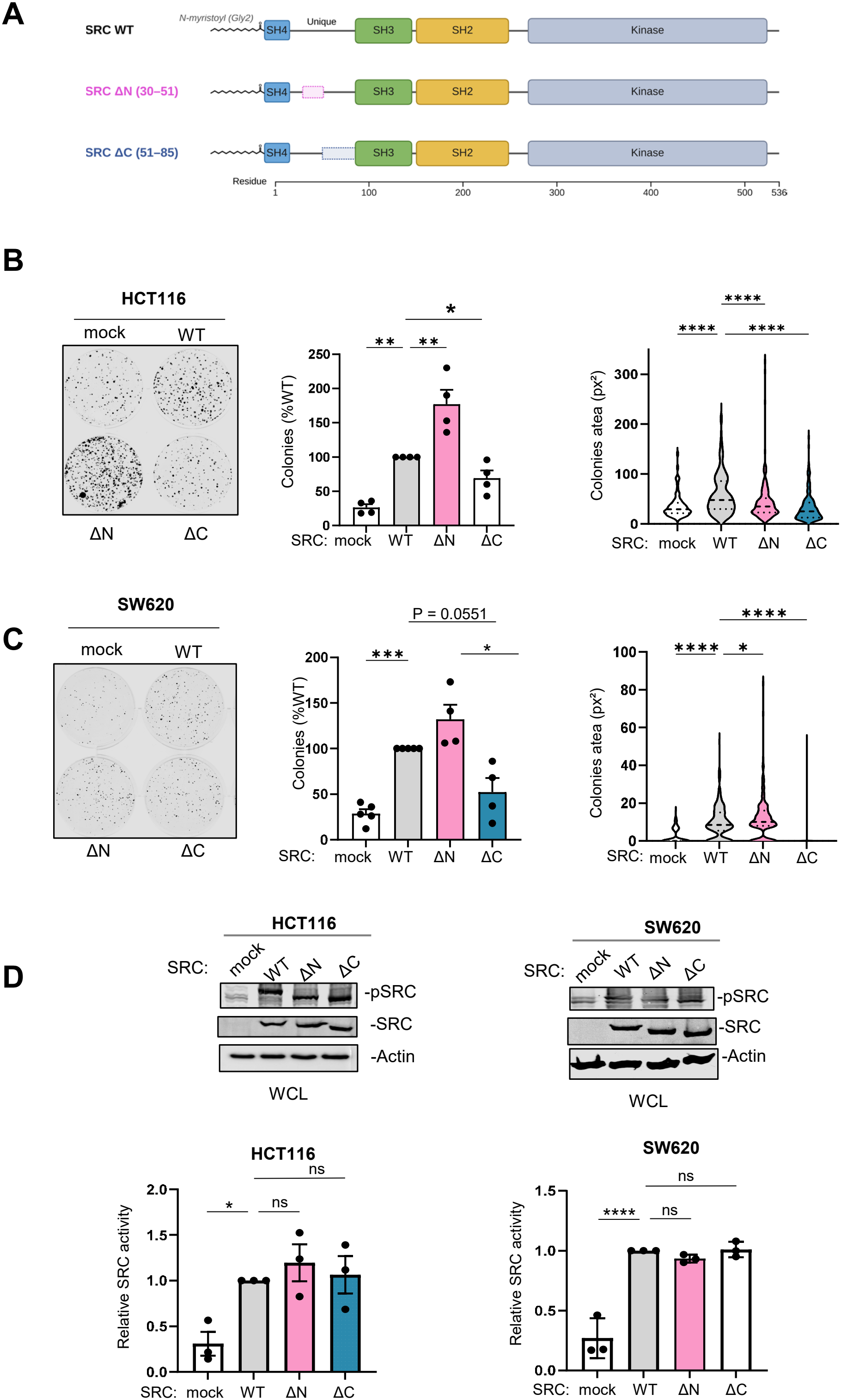
Opposing effects of N- and C-terminal SRC-UD deletions on SRC-driven clonogenic growth. **(A)** Schematic representation of SRC-WT (black), SRC-ΔN (Δ30–51, magenta), and SRC-ΔC (Δ51–85, blue), showing the SH4, UD, SH3, SH2, and kinase (SH1) domains. Deleted regions are indicated by dashed boxes. **(B, C)** Effects of SRC-UD deletions on clonogenic growth in HCT116 (B) and SW620 (C) cells expressing mock, SRC-WT, SRC-ΔN, or SRC-ΔC. Representative clonogenic assays, quantification of colony numbers relative to SRC-WT, and violin plots showing colony area distributions are shown. Colony numbers are presented as mean ± SEM (n = 4 independent experiments). **(D)** Representative immunoblots showing SRC expression, SFK activation-loop phosphorylation (pSFK), and β-actin in HCT116 and SW620 cells expressing the indicated constructs, together with quantification of relative SFK phosphorylation (mean ± SEM, n = 3 independent experiments). Statistical significance was determined using an unpaired two-tailed Student’s t-test for colony numbers and SFK phosphorylation, and ANOVA test for colony area. *P < 0.05, **P < 0.01, ***P < 0.001, ****P < 0.0001; ns, not significant.

### 2.3. The SRC-UD regulates molecular interactions without altering intrinsic kinase activity

To determine whether the opposing regulatory functions of the SRC-UD arise from modulation of SRC catalytic activity, we first compared the kinase activity of purified recombinant SRC deletion mutants in vitro. Neither deletion of the inhibitory N-terminal region (ΔN) nor deletion of the activating C-terminal region (ΔC) altered SRC kinase activity (Figure 3A). Consistent with these findings, SRC activation-loop phosphorylation at Y419, a surrogate marker of kinase activation, was unchanged in CRC cells expressing either mutant (Figure 2D). Furthermore, methionine methyl NMR spectroscopy ^[39]^ showed that deletion of the entire SH4-UD did not alter the chemical shifts of methionine residues within the kinase domain (Figure 3B), indicating that the disordered N-terminal region does not measurably influence the activation state of the catalytic domain under these experimental conditions. Given previous evidence for intramolecular fuzzy interactions between the UD and SH3 domains and the contribution of these domains to SRC clustering at membranes ^[24,27,31,35]^, we investigated whether increasing SRC concentration promotes intermolecular interactions involving these domains. Concentration-dependent NMR analysis of the non-myristoylated SH4-UD-SH3 module revealed pronounced chemical shift perturbations in the SH3 loops, particularly the RT loop, together with smaller but consistent perturbations in the C-terminal region of the UD (from residue 59 onwards) and the SH4 domain (residues 6–21) (Figure 3C,D). Moreover, signals from the folded SH3 domain and the C-terminal region of the UD exhibited concentration-dependent broadening, consistent with intermolecular association. This effect was more pronounced in the globular SH3 domain than in the disordered UD, consistent with the formation of intermolecular fuzzy complexes. Interestingly, residues within or adjacent to the SH4 domain previously shown to approach the C-terminal region of the UD within the intramolecular fuzzy complex ^[32]^ also exhibited concentration-dependent chemical shift perturbations (Figure 3C,D). Together, these observations suggest that the N- and C-terminal regions of the disordered SRC N-terminus participate in a dynamic network of intra- and intermolecular interactions that may contribute to their opposing effects on SRC oncogenic activity without altering its intrinsic catalytic activity.

**Figure 3.**
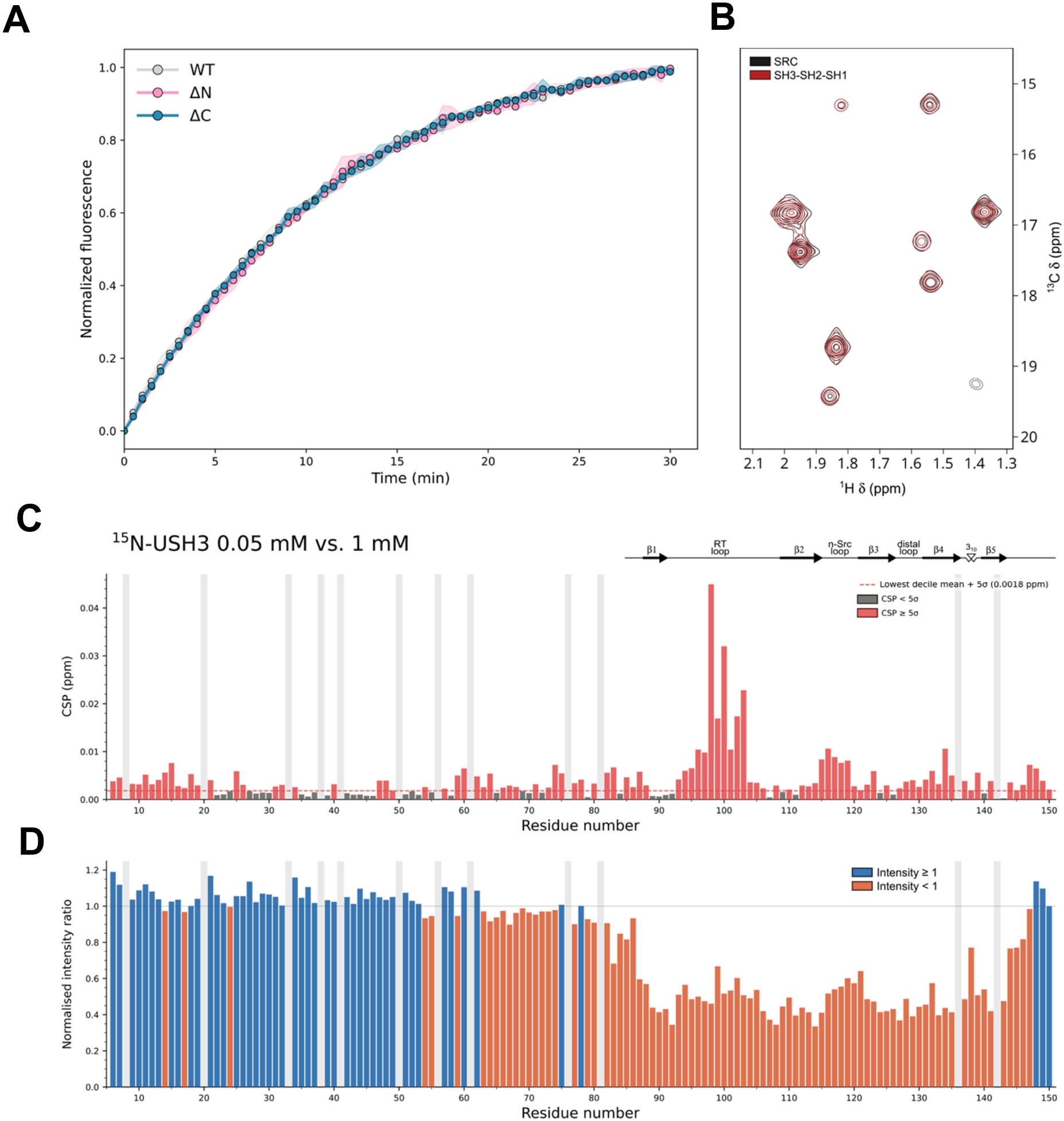
SRC-UD regulatory regions modulate intermolecular interactions without altering intrinsic kinase activity or kinase-domain conformation. **(A)** In vitro kinase activity of SRC WT (grey), SRC ΔN (magenta) and SRC ΔC (blue) measured with the PhosphoSens ChEF peptide assay. Reactions contained 5 nM pre-activated kinase, 20 µM peptide substrate and 1 mM ATP at 30 °C and were followed for 30 min. Each replicate was baseline-corrected to its value at t = 0 and normalized to its own maximum; points are the mean of three replicate reactions and shaded areas represent ± 1 SD. **(B)** Overlay of ¹H–¹³C SOFAST-methyl-TROSY spectra of selectively ¹³C-methyl-methionine-labelled full-length SRC (black) and of the SH3-SH2-SH1 construct lacking the SH4-Unique region (red), acquired at 25 °C on a 600 MHz spectrometer. The gray signal falls in the alanine Cβ methyl region and arises from natural-abundance ¹³C alanine methyl groups of the intrinsically disordered SH4-Unique region. **(C)** Combined ¹H–¹⁵N chemical shift perturbations of ¹⁵N-labelled USH3 (SH4-UD-SH3, residues 2–150) between 0.05 mM and 1 mM, plotted per residue. The dashed red line marks the significance threshold (mean of the lowest decile + 5σ = 0.0018 ppm); bars of residues above this threshold are shown in red and those below in grey. Grey vertical bands indicate prolines. The secondary-structure elements of the SH3 domain are drawn above the panel. **(D)** Corresponding normalized peak-intensity ratios (1 mM / 0.05 mM) per residue; blue bars indicate ratios ≥ 1 and orange bars ratios < 1.

### 2.4. The SRC-UD controls SRC self-association and selective RTK phosphorylation

We next examined whether the two DMS-defined regulatory regions of the SRC-UD control SRC self-association in cells. Co-immunoprecipitation experiments using epitope-tagged SRC mutants expressed in HEK293T cells revealed that SRC-ΔN displayed enhanced self-association compared with wild-type SRC, whereas SRC-ΔC exhibited reduced self-association (Figure 4A). These findings were independently supported by proximity ligation assays (PLA) (Figure 4B), which detect proteins in close proximity (<40 nm) ^[27]^, consistent with opposing effects of the two regulatory regions on SRC self-association in cells. Confocal microscopy showed comparable subcellular localization of all SRC variants (Figure S3A, Supporting Information), including robust plasma membrane localization, arguing against major changes in intracellular distribution as the cause of the observed differences in self-association.

**Figure 4.**
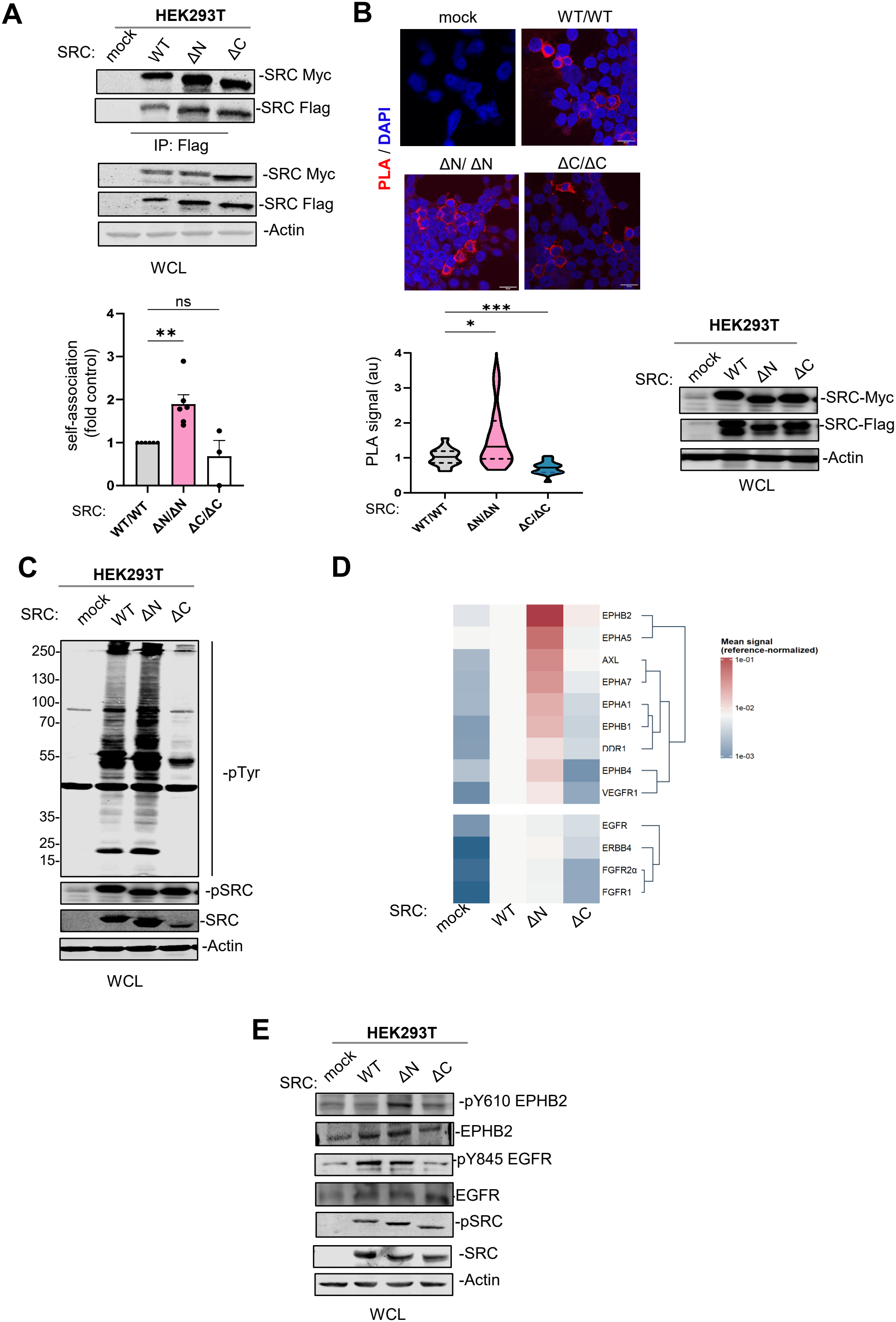
The SRC-UD controls SRC self-association and phospho-signaling. **(A)** SRC self-association assessed by co-immunoprecipitation of FLAG- and Myc-tagged SRC-WT or UD deletion mutants in HEK293T cells. Representative immunoblots and quantification relative to SRC-WT are shown (n = 4). **(B)** PLA analysis of SRC self-association in HEK293T cells. Representative confocal images (PLA, red; DAPI, blue), violin plots of relative PLA signal intensity per cell (250-300 cells per experiment), and immunoblots of SRC construct expression are shown (n = 4). **(C)** Effects of SRC-UD deletions on global protein tyrosine phosphorylation in HEK293T cells. **(D)** Heatmap of phosphorylation signals of selected RTKs in HEK293T cells expressing mock, SRC-WT, SRC-ΔN, or SRC-ΔC, normalized to the SRC-WT condition (mean, n = 3). **(E)** Immunoblot analysis of EPHB2 and EGFR phosphorylation using antibodies recognizing the conserved EPHA2/EPHB2 phosphorylation motif and EGFR Y845, respectively. Data in (A,B) are presented as mean ± SEM; n denotes independent experiments. Two-tailed unpaired Student’s t-test (A,B); *p < 0.05, **p < 0.01, ***p < 0.001; ns, not significant.

We next investigated the functional consequences of altered SRC self-association on cellular phospho-signaling. Despite unchanged intrinsic kinase activity, SRC-ΔN markedly increased global tyrosine phosphorylation in HEK293T cells compared with SRC-WT, whereas SRC-ΔC had the opposite effect (Figure 4C). Given the role of RTKs as SRC substrates and key signaling nodes in cancer cells ^[12,38,40–42]^, we examined the contribution of the SRC-UD to RTK phosphorylation by phospho-RTK profiling (Figure 4D, Figure S3B,C, Supporting Information). Consistent with previous findings in CRC cells ^[32,38]^, SRC-WT promoted phosphorylation of a broad range of RTKs in HEK293T cells. Compared with SRC-WT, SRC-ΔN selectively enhanced phosphorylation of adhesion- and migration-associated RTKs, including members of the EPH, DDR, and VEGFR families, with particularly pronounced effects on EPHA6, EPHA7, EPHB1, EPHB2, and EPHB4 (Figure 4D). Notably, SRC-ΔN did not detectably affect the phosphorylation of canonical growth factor receptors, including members of the EGFR, FGFR, and IGF1R families. In contrast, SRC-ΔC broadly reduced RTK phosphorylation, including that of canonical growth factor receptors (Figure 4D, Figure S3B,C, Supporting Information). These findings indicate that the SRC-UD-C region broadly supports SRC-mediated RTK phosphorylation, whereas the SRC-UD-N region selectively restrains phosphorylation of a subset of RTKs associated with cell adhesion and migration.

To further validate the differential regulation of RTK phosphorylation by the SRC-UD, we examined SRC-mediated phosphorylation of EPHB2 and EGFR by immunoblotting. SRC-ΔN markedly enhanced SRC-induced EPHB2 phosphorylation (Figure 4E), as assessed using a phospho-specific antibody recognizing the conserved EPHA2/EPHB2 phosphorylation motif (Figure S3D, Supporting Information). In contrast, SRC-mediated phosphorylation of EGFR at Y845 was unaffected by SRC-ΔN (Figure 4E). Together, these findings link SRC-UD-dependent regulation of SRC self-association to selective RTK phosphorylation, independently of changes in intrinsic SRC kinase activity.

### 2.5. The SRC-UD controls the signaling output of SRC nanoclusters

To investigate how the UD regulates the signaling output of SRC nanoclusters, we used the previously developed optogenetic SRC probe (OptoSRC) in MDCK cells (Figure 5A) ^[43]^. OptoSRC consists of a non-myristoylated, cytosolic SRC kinase carrying the SH2-defective R175L and activating Y527F mutations (SRCΔ1–14/R175L/Y527F), fused to the light-inducible CRY2 oligomerization module and mCherry. Upon blue-light illumination, CRY2 rapidly and reversibly induces SRC clustering ^[43]^. By bypassing endogenous mechanisms controlling SRC activation and assembly, this system allows us to assess the contribution of the UD to the signaling competence of clustered SRC. To this end, we generated OptoSRC mutants lacking either the N-terminal (ΔN) or C-terminal (ΔC) regulatory region. Upon photoactivation using total internal reflection fluorescence (TIRF) microscopy, OptoSRC efficiently accumulated at focal adhesions (Figure 5B), and sustained activation promoted invadosome formation, an early event in the cellular invasive program (Fig. 5C; Supplementary movie S1)^[43]^. Deletion of the C-terminal region almost completely abolished OptoSRC recruitment to focal adhesions and severely impaired invadosome formation (Figure 5B, Figure S4, Supporting Information). In contrast, deletion of the N-terminal region slightly reduced OptoSRC accumulation at focal adhesions (Figure 5B) while enhancing invadosome formation (Figure 5C; Supplementary movie S2), revealing a gain-of-function phenotype. These findings indicate that the UD regulates the signaling properties of SRC nanoclusters beyond their initial CRY2-mediated assembly. Notably, the enhanced invadosome formation induced by OptoSRC-ΔN despite its reduced recruitment to focal adhesions suggests that the signaling output of SRC nanoclusters is not solely determined by their accumulation at adhesion sites.

**Figure 5.**
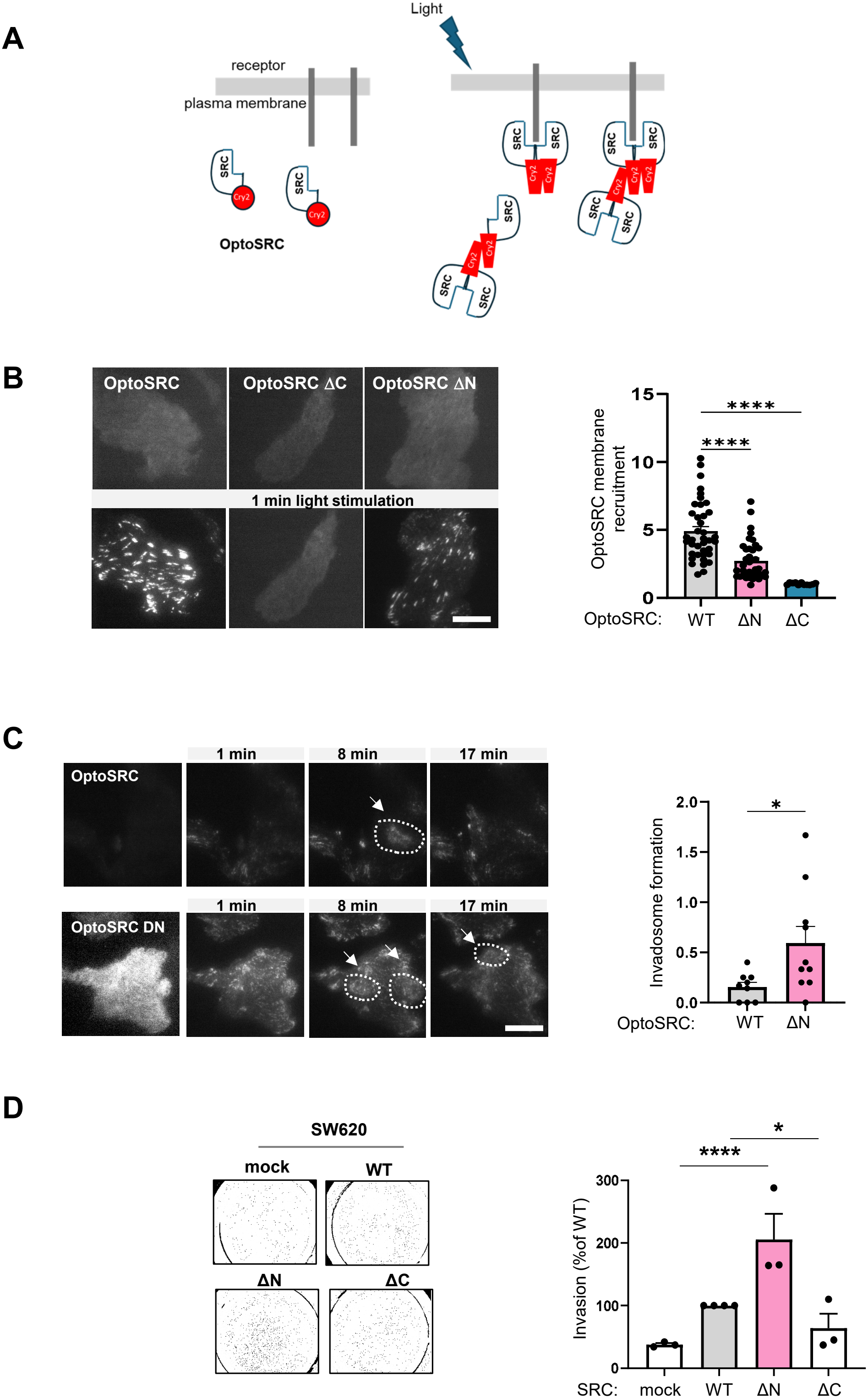
The SRC-UD regulates the signaling output of optogenetically induced SRC clusters and promotes CRC cell invasion. **(A)** Schematic representation of the OptoSRC system. Non-myristoylated SRC (R175L/Y527F) fused to CRY2 and mCherry undergoes blue-light-induced clustering and recruitment to membrane-associated proteins. **(B)** Effects of SRC-UD deletions on OptoSRC recruitment to membrane adhesion sites in MDCK cells. Representative TIRF images before and after 1 min of blue-light stimulation and quantification of membrane recruitment are shown (15–20 cells per experiment, n = 3). **(C)** Effects of SRC-UD deletions on OptoSRC-induced invadosome formation in MDCK cells. Representative time-lapse images and quantification are shown (10–20 cells per experiment). Arrows and dotted outlines indicate invadosomes (see also Figure S4, Supporting Information). **(D)** Effects of SRC-UD deletions on invasion of SW620 cells, normalized to the SRC-WT condition. Data are presented as mean ± SEM (n = 3 independent experiments in B,C). Mann–Whitney test (B,C) and two-tailed unpaired Student’s t-test (D). *p < 0.05, ***p < 0.001, ****p < 0.0001.

Given the role of invadosomes in extracellular matrix degradation and invasive migration ^[44]^, we next examined whether the two UD regulatory regions similarly control SRC-driven cancer cell invasion. Consistent with previous reports ^[12,32,38]^, expression of SRC-WT in SW620 CRC cells significantly increased Matrigel invasion in Boyden chamber assays (Figure 5D). Consistent with the OptoSRC results, SRC-ΔN further enhanced invasion, whereas SRC-ΔC markedly impaired this response (Figure 5D). Collectively, these findings identify the SRC-UD as a key regulator of the signaling competence of SRC nanoclusters and reveal opposing contributions of its two regulatory regions to SRC-driven cancer cell invasion.

### 2.6. Pharmacological targeting of UD-dependent SRC self-association and oncogenic signaling

To pharmacologically target this newly identified regulatory mechanism, we exploited our previously developed FRET-based biosensor comprising the SRC SH4-UD-SH3 module flanked by two fluorescent proteins ^[45]^. Ligand-induced conformational changes within this module alter FRET efficiency, enabling the identification of compounds targeting this regulatory region. High-throughput screening of 1,669 compounds (1,443 FDA-approved drugs and 226 anticancer agents) identified several hits, including the hepatitis C virus NS5A inhibitors ledipasvir and daclatasvir, and eltrombopag (Eltro), a clinically approved thrombopoietin receptor (MPL/TPO-R) agonist ^[46]^. All three compounds inhibited SRC-driven transformation, as assessed by clonogenic growth of CRC cells at 10 μM, with Eltro showing the strongest inhibitory effect, followed by ledipasvir and daclatasvir. Notably, Eltro and ledipasvir also suppressed the gain-of-function phenotype of SRC-ΔN, suggesting that their effects may involve the UD-dependent regulatory mechanism ^[47]^ (Figure 6A; Figure S5A, Supporting Information).

**Figure 6.**
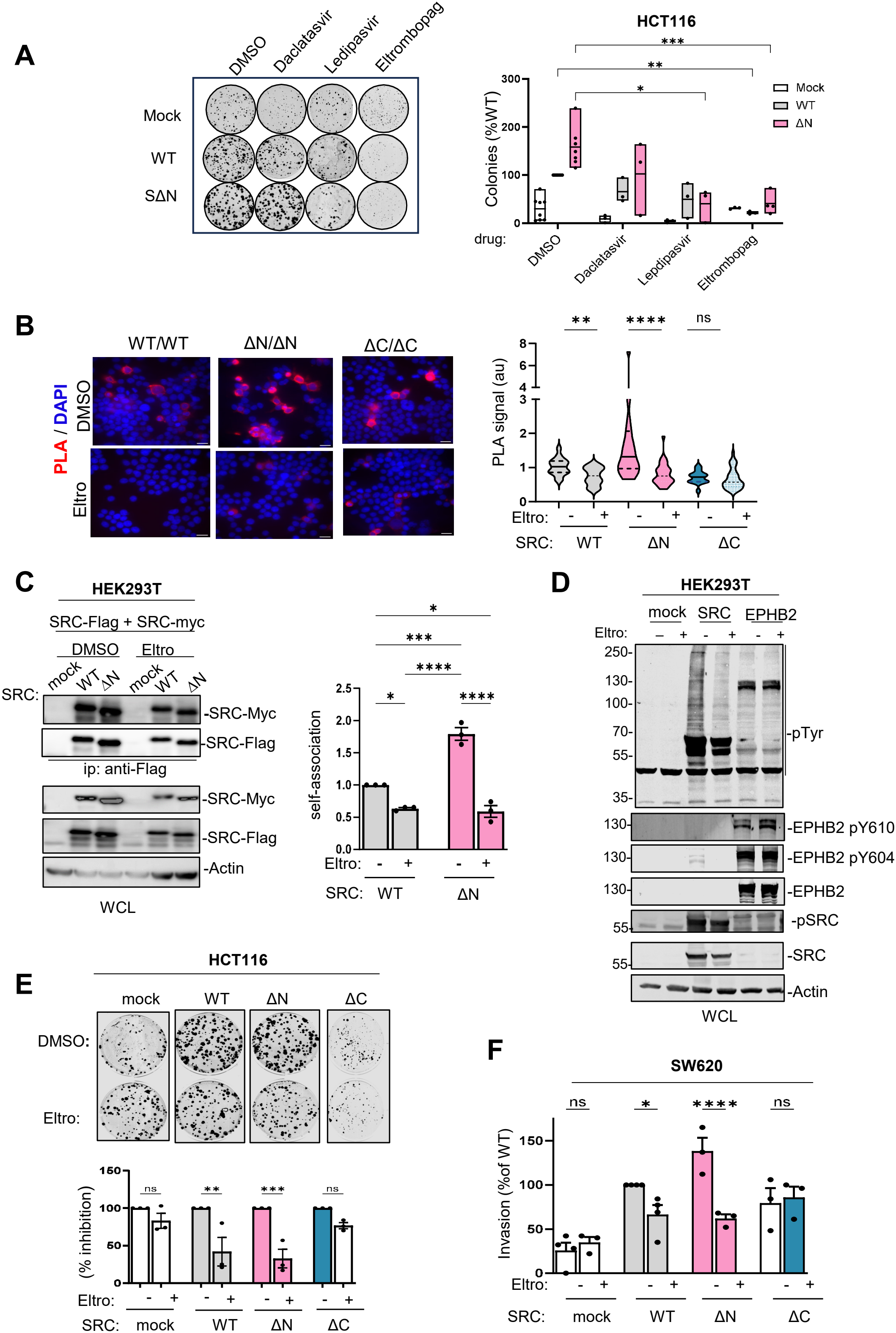
Eltrombopag disrupts SRC self-association and attenuates UD-dependent oncogenic signaling. **(A)** Clonogenic growth of HCT116 cells expressing mock, SRC-WT, or SRC-ΔN following treatment with vehicle, Daclatasvir, Ledipasvir, or Eltrombopag (10 µM; n = 3–5). **(B)** Effects of Eltro (5 µM) on SRC self-association assessed by PLA in HEK293T cells. Representative confocal images (PLA, red; DAPI, blue) and violin plots of relative PLA signal intensity per cell are shown (n = 4). **(C)** SRC self-association assessed by co-immunoprecipitation of FLAG- and Myc-tagged SRC-WT or SRC-ΔN following Eltro treatment (5 µM), with quantification relative to vehicle-treated SRC-WT (n = 3). **(D)** Effects of Eltro (5 µM) on global protein tyrosine phosphorylation and EPHB2 phosphorylation in HEK293T cells. **(E,F)** Effects of Eltro (5 µM) on HCT116 clonogenic growth (E, n = 3) and SW620 cell invasion (F, n = 3–4), relative to the corresponding vehicle-treated controls (E) or vehicle-treated SRC-WT cells (F). Data are presented as mean ± SEM where indicated; n denotes independent experiments. Two-tailed unpaired Student’s t-test; *p < 0.05, **p < 0.01, ***p < 0.001, ****p < 0.0001; ns, not significant.

We therefore selected Eltro for further mechanistic characterization. Importantly, transcripts encoding its canonical target, TPO-R, were barely detectable in the CRC cell models examined (Figure S5B, Supporting Information), suggesting a TPO-R-independent mechanism of action. Both PLA (Figure 6B) and co-immunoprecipitation (Figure 6C) analyses showed that Eltro reduced SRC self-association. Notably, Eltro inhibited the enhanced self-association of SRC-ΔN but did not significantly affect the residual self-association of SRC-ΔC (Figure 6B), supporting a preferential effect on the UD-dependent component of SRC self-association. Consistent with these findings, Eltro attenuated SRC-induced protein tyrosine phosphorylation (Figure 6D, Figure S5C, Supporting Information), including phosphorylation of EPHB2 (Figure S5D,E, Supporting Information), without detectably affecting SFK activation-loop phosphorylation (Figure 6D). Furthermore, in vitro kinase assays and methionine methyl NMR spectroscopy showed that Eltro neither inhibited the intrinsic catalytic activity of SRC (Figure S6A, Supporting Information) nor measurably altered the chemical shifts of methionine residues within its kinase domain (Figure S6B, Supporting Information). These findings suggest that Eltro does not directly interact with the kinase domain and further support the absence of detectable coupling between the UD and the catalytic domain under these experimental conditions.

Functionally, Eltro suppressed the enhanced clonogenic growth (Figure 6E) and invasive phenotype (Figure 6F) driven by SRC-ΔN but did not significantly affect the residual invasion associated with SRC-ΔC (Figure 6E,F). Together, these findings identify Eltro as a proof-of-concept compound for pharmacologically targeting UD-dependent SRC self-association and its associated oncogenic signaling without inhibiting SRC catalytic activity.

### 2.7. Targeting SRC-UD-dependent signaling suppresses CRC stemness-associated properties and tumorigenicity

Cancer stem cell (CSC)-associated properties play a critical role in CRC initiation and progression ^[48]^, and accumulating evidence implicates SRC signaling in the expansion of intestinal stem and progenitor cell populations and the acquisition of CSC-associated properties during colorectal tumorigenesis ^[6,9,41,49]^. To determine whether the UD-dependent regulatory mechanism contributes to these pathologically relevant properties and whether they can be pharmacologically targeted, we first assessed colonosphere formation in CRC cells. In HCT116 cells, SRC overexpression increased colonosphere formation (Figure 7A). This effect was further enhanced by expression of SRC-ΔN, whereas deletion of the C-terminal region of the UD (SRC-ΔC) markedly attenuated the response. A similar, although less pronounced, trend was observed in SW620 cells (Figure S7A, Supporting Information). Notably, SRC expression also increased colonosphere size in SW620 cells, and this effect was dependent on the integrity of the SRC-UD, further supporting a role for the UD in promoting the expansion of sphere-forming cell populations (Figure S7A, Supporting Information). Thus, the SRC-UD contributes not only to colonosphere-forming capacity but also to colonosphere growth, with the latter phenotype particularly evident in SW620 cells.

**Figure 7.**
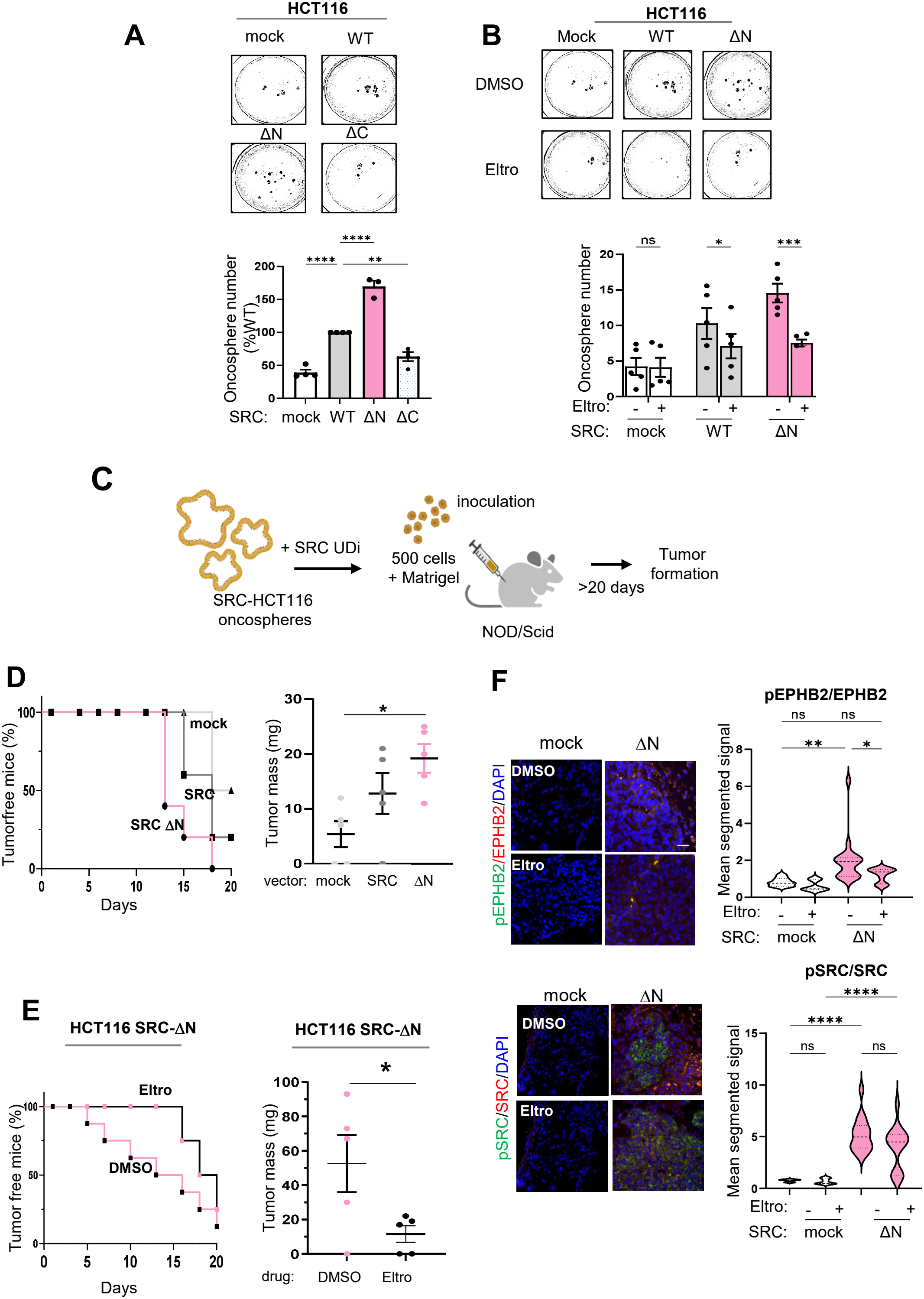
Pharmacological targeting of SRC-UD-dependent signaling suppresses CRC stemness-associated properties and tumor-initiating capacity. **(A)** Colonosphere formation in HCT116 cells expressing mock, SRC-WT, SRC-ΔN, or SRC-ΔC. Representative images and quantification relative to SRC-WT are shown (mean ± SEM, n = 3–4). **(B)** Effects of Eltro (5 µM) on colonosphere formation in HCT116 cells expressing mock, SRC-WT, or SRC-ΔN (mean ± SEM, n = 5). **(C)** Schematic representation of the tumor initiation assay. Dissociated colonosphere cells (500 cells per inoculation), pretreated overnight with vehicle or Eltro where indicated, were injected subcutaneously into immunodeficient mice. **(D)** Effects of SRC-UD deletions on tumor initiation and tumor mass in vivo. **(E)** Effects of Eltro (5 µM) on SRC-ΔN-dependent tumor initiation and tumor mass (log-rank test, p = 0.00189; exact permutation test, p = 0.00794). In (D,E), Kaplan–Meier curves (left) and tumor mass (right) are shown (n = 5 mice per group). **(F)** Representative immunofluorescence images and quantification of EPHB2 and SFK phosphorylation in SRC-ΔN-derived tumors following vehicle or Eltro treatment. pEPHB2 or pSFKs (green), total EPHB2 or SRC (red), and DAPI (blue). Violin plots show relative phosphorylation signals (5 fields per tumor, n = 3–4 mice per group). Two-tailed unpaired Student’s t-test for colonosphere numbers and tumor mass; log-rank (Mantel–Cox) test for tumor-free survival, Statistical significance was determined using an unpaired two-tailed Student’s t-test for colonosphere number and tumor mass, the log-rank (Mantel–Cox) test for tumor-free survival, and two-way ANOVA followed by Šídák’s multiple comparisons test for immunofluorescence quantification. *p < 0.05, **p < 0.01, ***p < 0.001, ****p < 0.0001; ns, not significant.

We next examined the effect of Eltro on colonosphere formation in HCT116 cells. Eltro preferentially inhibited SRC-associated colonosphere formation, including the enhanced colonosphere-forming capacity conferred by SRC-ΔN (Figure 7B), consistent with its ability to interfere with UD-dependent oncogenic signaling (Figure 7B). Dose-response analysis revealed a concentration-dependent inhibition, with an IC₅₀ of approximately 3 μM (Figure SB,C Supporting Information). A similar dose-dependent effect was observed on SRC-induced phospho-signaling (IC₅₀ of 1 μM) (Figure S7C Supporting Information). These findings support a link between the modulation of SRC-dependent phospho-signaling by Eltro and its inhibitory effect on CSC-associated properties.

To determine whether these in vitro effects translated into altered tumor-initiating capacity in vivo, we performed xenograft assays with colonospheres derived from HCT116 cells expressing mock, SRC-WT, or SRC-ΔN (Figure 7C), following our previously established tumor initiation protocol described by Nguyen et al. ^[9]^. Following subcutaneous inoculation of 500 dissociated colonosphere cells into NOD/SCID mice, tumors became detectable approximately 18 days after inoculation (Figure 7D). SRC-WT expression produced only a modest trend toward increased tumor incidence, whereas SRC-ΔN markedly increased tumor incidence (Figure 7D), consistent with its enhanced CSC-associated phenotype in vitro. Tumors derived from SRC-ΔN-expressing cells also exhibited significantly greater mass (Figure 7D), indicating that disruption of the UD-dependent regulatory mechanism enhances both tumor establishment and subsequent tumor growth in vivo.

We next evaluated whether pharmacological targeting of SRC-UD-dependent signaling could attenuate the enhanced tumorigenic phenotype associated with SRC-ΔN. HCT116-SRC-ΔN colonospheres were pretreated overnight with Eltro (5 μM) before subcutaneous inoculation into NOD/SCID mice. Eltro markedly reduced tumor incidence and significantly decreased tumor mass (Figure 7E). In contrast, Eltro had no detectable inhibitory effect on tumor formation by mock-transduced HCT116 cells (Figure S8A, Supporting Information), supporting a preferential effect on the tumorigenic phenotype associated with SRC-ΔN expression.

To investigate the underlying mechanism, we analyzed SRC-dependent EPHB2 phosphorylation in xenograft tumor sections by immunofluorescence using a phospho-specific antibody. EPHB2 phosphorylation levels, assessed by the pEPHB2/EPHB2 ratio, were increased in SRC-ΔN-expressing tumors compared with control tumors. Eltro pretreatment markedly reduced EPHB2 phosphorylation without detectably affecting SRC activation-loop phosphorylation, as assessed by the pSRC/SRC ratio (Figure 7F). These findings are consistent with inhibition of SRC-UD-dependent downstream signaling rather than suppression of SRC activation.

To investigate whether EPHB2 signaling functionally contributes to the oncogenic properties conferred by SRC-ΔN, we used HCT116-SRC-ΔN cells grown as Matrigel-embedded tumoroids as a rapid ex vivo model to assess SRC-driven tumorigenic potential. This assay provides a complementary three-dimensional growth readout. Pharmacological inhibition of SFK activity markedly reduced SRC-ΔN-induced tumoroid formation (Figure 8A), consistent with the contribution of SRC kinase signaling to this phenotype. Interestingly, pharmacological inhibition of EPHB2 activity ^[41]^ produced a similar inhibitory effect (Figure 8A), supporting a functional contribution of EPHB2 signaling to the enhanced three-dimensional growth driven by SRC-ΔN.

**Figure 8.**
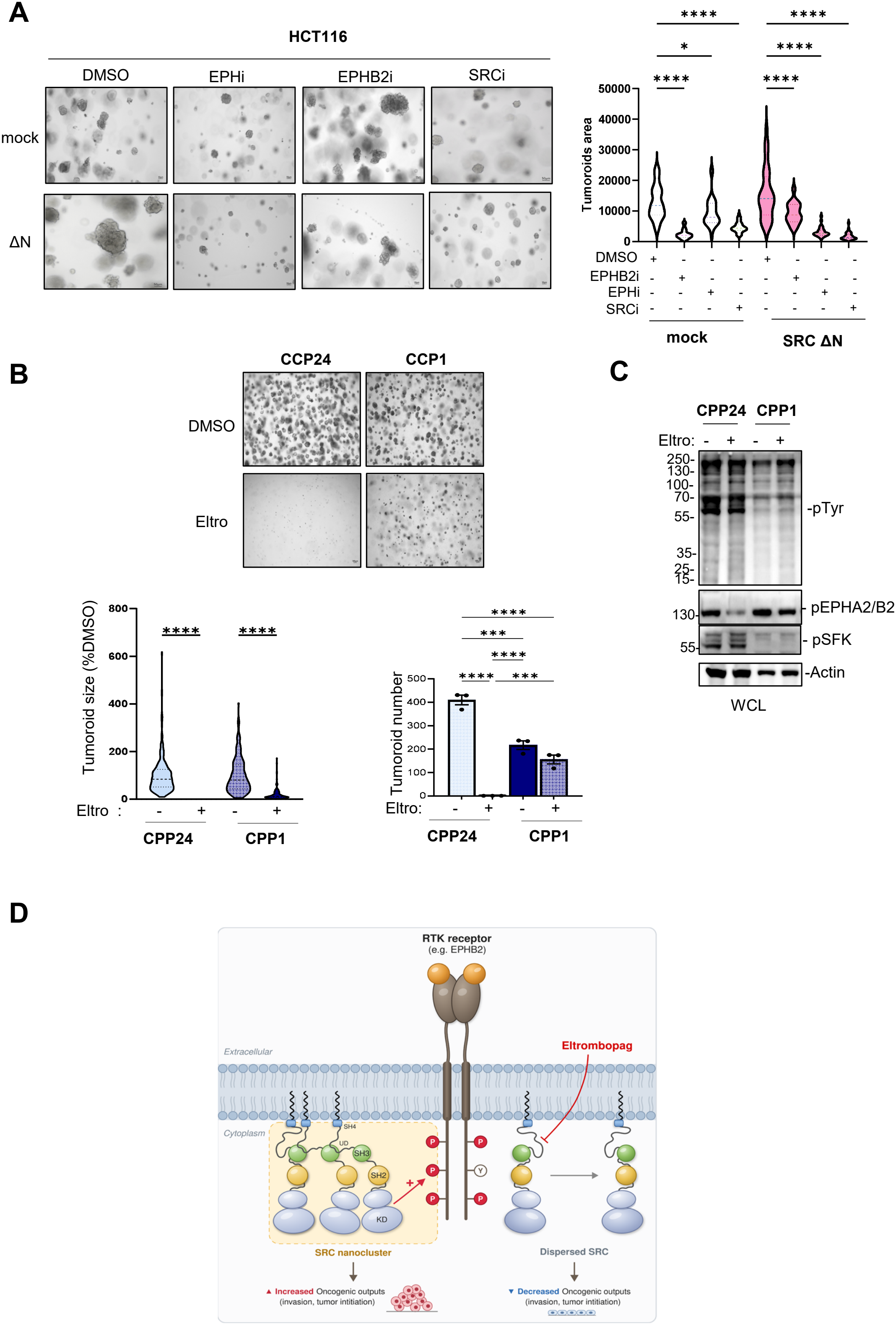
Targeting SRC-UD-dependent signaling impairs EPHB2-associated tumoroid formation and growth in CRC models. **(A)** Effects of SRC (SRCi: eCF506, 100 nM) and EPH receptor inhibitors (pan-EPH inhibitor, EPHi: ALW-II-41–27, 100 nM; EPHB2i: ALW-II-49–7, 200 nM) on tumoroid growth in HCT116 cells expressing mock or SRC-ΔN. Representative images and violin plots of tumoroid area are shown. **(B)** Effects of Eltro on patient-derived CRC tumoroids (CPP24 and CPP1). Representative images and quantification of tumoroid size relative to vehicle-treated controls and tumoroid numbers are shown. **(C)** Effects of eltrombopag (3 h) on phospho-signaling in CPP24 and CPP1 tumoroids. Whole-cell lysates were immunoblotted for pTyr, pEPHA2/B2, pSFK, and β-actin. **(D)** Proposed model of UD-dependent SRC self-association promoting RTK phosphorylation and oncogenic responses (left), and its disruption by Eltro (right). Data are presented as mean ± SEM (25–50 tumoroids per condition for size measurements; n = 3 experiments). Mann–Whitney test for tumoroid size and two-tailed unpaired Student’s t-test for tumoroid numbers. *p < 0.05, ***p < 0.001, ****p < 0.0001.

Finally, to assess the relevance of this approach in models more closely reflecting human CRC, we examined the effects of Eltro in ex vivo tumoroid models established from patient-derived CRC samples (CPP1 and CPP24) ^[50]^. Eltro markedly inhibited tumoroid formation in CPP24, which exhibited high basal SFK activity, as assessed by activation-loop phosphorylation, whereas residual tumoroid growth, in terms of both number and size, persisted in CPP1, which displayed lower basal phospho-signaling activity (Figs. 8B and 8C). Importantly, TPO-R transcripts were barely detectable in both patient-derived models (Figure S5B, Supporting Information), further supporting a TPO-R-independent mechanism of action of Eltro (Figure S5B, Supplementary Information). Biochemical analyses of established tumoroids further showed that short-term Eltro treatment (3 h) reduced protein tyrosine phosphorylation, including EPHA2/B2 phosphorylation, in CPP24, but not detectably in CPP1 (Fig. 8C). Consistent with our previous findings, Eltro did not detectably affect SFK activity, as assessed by the same marker (Fig. 8C), supporting its ability to modulate SRC signaling output without altering SFK activation. These findings support the antitumor activity of Eltro in patient-derived CRC models and suggest that its effects may be particularly pronounced in tumors with elevated SFK activity. Collectively, our results identify the SRC-UD as a therapeutically actionable regulatory element and provide proof of concept that pharmacological targeting of SRC-UD-dependent signaling can suppress CRC stemness-associated properties and tumorigenicity without directly inhibiting SRC catalytic activity (Fig. 8D).

## 3. DISCUSSION

Despite decades of investigation establishing SRC as a major oncogenic driver and therapeutic target, clinical strategies based on ATP-competitive SRC inhibitors have largely yielded disappointing results in solid tumors, including CRC ^[13–16]^. Limited efficacy, adaptive resistance, off-target effects, and toxicity have highlighted the limitations of targeting SRC exclusively through its catalytic activity. Our study identifies an additional, non-catalytic layer of SRC regulation mediated by its intrinsically disordered UD, which controls SRC self-association, membrane organization, and oncogenic signaling output. We identify two extended regulatory regions within the UD that exert opposing effects on SRC oncogenic activity and provide evidence for the pharmacological accessibility of this regulatory mechanism, offering a rationale for targeting the organization of oncogenic SRC signaling beyond its ATP-binding site.

Our results support a model in which the SRC-UD comprises two functionally distinct regulatory regions. The C-terminal region supports SRC self-association and the organization of signaling-competent assemblies, whereas the N-terminal region exerts a negative regulatory influence on this function. The gain-of-function phenotype associated with N-terminal deletion suggests that this region constrains or modulates the functional configuration of the C-terminal segment. This interpretation is consistent with our previous work identifying the unique lipid-binding region (ULBR), located within the C-terminal part of the UD, as a critical determinant of SRC oncogenic activity ^[32]^, as well as with recent studies showing that SRC clustering modulates oncogenic signaling ^[25,27,32]^. Together, these findings establish the UD as an active regulatory platform integrating molecular and membrane-dependent interactions to control SRC function.

Our NMR analyses provide insights into the underlying molecular mechanism, suggesting that the C-terminal region of the UD participates in intermolecular interactions involving the SH3 domain. These observations extend previous studies describing intramolecular fuzzy interactions between the UD and SH3 domain and the contribution of these domains to SRC clustering at membranes ^[26,27,31,35]^. The concentration-dependent NMR perturbations observed in the C-terminal region of the UD support its involvement in intermolecular association, whereas the N-terminal region may favor intramolecular interactions, thereby limiting SRC self-association or the organization of intermolecular assemblies. Such a dynamic interplay between intra- and intermolecular interactions could account, at least in part, for the opposing regulatory functions of the two UD regions. Consistent with this model, our optogenetic analyses reveal that the UD regulates not only the recruitment of SRC assemblies to focal adhesions, potentially through interactions with proline-rich proteins, but also their downstream signaling output. Importantly, all OptoSRC constructs retain a functional SH3 domain, constitutive kinase activity, and the capacity for light-induced oligomerization. The enhanced invadosome formation induced by OptoSRC-ΔN despite its reduced recruitment to focal adhesions suggests that the UD regulates the efficiency with which SRC assemblies elicit downstream cellular responses, independently of their initial assembly and extent of accumulation at adhesion sites. Although the precise molecular mechanism remains to be established, the SH3-dependent recruitment of light-induced OptoSRC assemblies to focal adhesions ^[43]^ raises the possibility that UD-dependent interactions regulate substrate accessibility and/or recognition within these structures, either directly or by modulating SH3-mediated interactions. Together, these findings support a model in which dynamic UD–SH3 interactions regulate SRC self-association and the functional organization of SRC assemblies, thereby shaping their downstream signaling output.

An important consequence of this regulatory mechanism is its impact on RTK signaling. Although the intrinsic kinase activity of SRC remains unchanged, UD-dependent regulation of SRC self-association substantially influences global tyrosine phosphorylation, potentially by modulating SRC access to membrane-associated substrates, including RTKs. Interestingly, the two regulatory regions of the UD exert distinct effects on RTK phosphorylation. Whereas the C-terminal region broadly supports SRC-mediated RTK phosphorylation, the N-terminal region selectively restrains the phosphorylation of a subset of RTKs involved in cell adhesion and tissue organization, including members of the EPH receptor family. This mechanism may be particularly relevant in CRC, where EPH receptors contribute to intestinal epithelial homeostasis and tumor progression ^[12,41,51–53]^. Our previous work identified EPHA2 as an important component of SRC-dependent oncogenic signaling in CRC and showed that its stability is regulated by the negative signaling regulator SLAP ^[12]^. In addition, studies using intestinal epithelial models and Slap-deficient mice have implicated an EPHB2–SRC signaling pathway in the regulation of intestinal stem cell activity and tumorigenic processes ^[12,41,51–53]^. These observations place EPH receptors at the intersection of SRC-dependent signaling and intestinal epithelial regulation. Our present findings further suggest that the SRC UD may influence this signaling network, potentially contributing to CSC-associated properties.

Several limitations and questions arise from our study. First, our DMS approach assessed individual amino acid substitutions and may therefore have missed cooperative effects involving multiple residues. This limitation may be particularly relevant for IDRs, where regulatory functions can emerge from distributed and dynamic molecular interactions rather than from individual residues. Combinatorial mutagenesis coupled with structural and functional analyses will be required to further define these regulatory determinants. Second, although deletion of the two regulatory regions did not affect intrinsic SRC kinase activity under our experimental conditions, phosphorylation of specific residues within the UD has previously been shown to influence SRC catalytic activity ^[30]^. How these post-translational modifications intersect with UD-dependent regulation of SRC self-association remains to be established. Finally, whether this regulatory mechanism extends to other SRC family kinases (SFKs) remains an important question. Despite limited primary sequence conservation, previous studies suggest that the conformational plasticity and dynamic organization of intrinsically disordered UDs may be conserved across SFKs ^[31]^. Moreover, our previous identification of FYN as a UD-dependent SRC interactor and substrate in CRC ^[32]^ raises the possibility that these domains contribute to interactions between distinct family members. Such interactions could favor the formation of heterotypic kinase assemblies and provide an additional level of regulation of oncogenic signaling. Determining whether UD-dependent organization is conserved across SFKs will therefore be important both mechanistically and therapeutically.

Our findings also identify the SRC-UD as a pharmacologically accessible regulatory element. Eltro and, potentially, other compounds identified through our screening strategy provide proof of concept for targeting SRC oncogenic functions beyond its intrinsic kinase activity. Eltro reduced SRC self-association and associated oncogenic signaling without inhibiting SRC catalytic activity and suppressed CRC stemness-associated properties, invasion, and tumorigenicity. Although Eltro was originally developed as a TPO-R agonist ^[54,55]^, TPO-R-independent biological effects have also been reported ^[56,57]^. The absence of detectable TPO-R expression in the CRC cell models examined here (Figure S5B, Supplementary Information) favors a TPO-R-independent mechanism in this context, although contributions from other cellular targets cannot be excluded. Our findings suggest that modulation of UD-dependent SRC signaling may represent an additional mechanism of eltrombopag action. The molecular determinants underlying this effect remain to be established.

More broadly, the clinical approval of Eltro for the treatment of thrombocytopenia ^[49]^ provides an opportunity to explore its potential antitumor activity through retrospective analyses of cancer patients receiving this treatment. Given that total circulating Eltro concentrations in treated patients can reach the micromolar range ^[58]^, potentially overlapping with the concentrations used in our experiments, our findings raise the possibility that modulation of SRC signaling could contribute to its biological effects in certain contexts. Interestingly, our observations in patient-derived CRC tumoroids suggest that tumors exhibiting elevated SFK activity may be particularly sensitive to this approach, a possibility that warrants investigation in a larger panel of patient-derived models. Together with the development of derivatives displaying improved selectivity for UD-dependent SRC regulation and favorable pharmacological properties, these studies could help establish the translational potential of targeting this regulatory element of SRC.

Finally, our findings raise the possibility that IDRs represent a more general regulatory layer in oncogenic signaling. IDRs are prominent features of other signaling proteins. In the ABL family, the C-terminal IDR contributes to protein function and stability ^[59]^, while BCR-ABL signaling complexes and ABL2-tubulin phase separation illustrate distinct modes of higher-order organization ^[60,61]^. Recent work suggests that kinase condensates can enrich ATP and promote autophosphorylation ^[62]^, and membrane-dependent assembly has also been described for BTK ^[63]^, in the broader context of condensate-mediated immune signaling ^[64]^. However, condensation is not necessarily required for oncogenic signaling, as low-order assemblies can sustain signaling by oncogenic RTK fusions ^[23]^. IDRs also contribute to the organization of RAS family small GTPases ^[65,66]^. Whether similar principles of conformational and membrane-dependent regulation operate in these systems remains an intriguing question. Targeting disordered regulatory domains or their associated membrane assemblies, including SRC nanoclusters, could thus open new therapeutic avenues beyond conventional active-site inhibition.

In conclusion, our study uncovers a regulatory mechanism through which the SRC-UD controls the organization and oncogenic output of SRC signaling independently of changes in its intrinsic kinase activity. By connecting UD-dependent molecular interactions to membrane-associated signaling, EPH receptor phosphorylation, and CRC tumor-initiating properties, we identify a previously underappreciated dimension of SRC oncogenic function. The pharmacological accessibility of this mechanism opens new perspectives for targeting the structural organization of oncogenic signaling networks.

## 4. EXPERIMENTAL SECTION

### 4.1. Reagents and antibodies

Reagents and antibodies are described in the Supporting Information.

### 4.2. Cell culture

HCT116, SW620, HEK293T, and MDCK cell lines were obtained from the American Type Culture Collection (ATCC, Rockville, MD, USA). Patient-derived CRC cell lines CPP1and CPP24 were described previously ^[50]^ and were kindly provided by Julie Pannequin. KG1 leukemic cells were kindly provided by Guillaume Bossis. Cells were maintained in DMEM GlutaMAX (Invitrogen) supplemented with 10% FCS, 100 U/mL penicillin, and 100 µg/mL streptomycin at 37 °C in a humidified atmosphere containing 5% CO₂. KG1 cells were cultured in RPMI medium (Gibco) instead of DMEM. All cell lines were routinely tested for mycoplasma contamination. Detailed culture conditions are provided in the Supporting Methods.

### 4.3. Plasmids, transfection, and retroviral infection

Wild-type SRC (SRC-WT) and three SRC unique domain (UD) deletion variants were used in this study: SRC-Δ19–51 (deletion of residues 19–51), SRC-ΔN (deletion of residues 30–51), and SRC-ΔC (deletion of residues 51–85). Deletion mutants were generated by site-directed mutagenesis using the QuikChange II XL Site-Directed Mutagenesis Kit (Agilent Technologies). HEK293T cells were transfected using JetPEI (Polyplus-transfection); HCT116 and SW620 cells were retrovirally transduced as previously described ^[12,32,41]^. Oligonucleotide sequences and detailed protocols are provided in the Supporting Methods.

### 4.4. SRC-UD deep mutational scanning and bioinformatic analysis

A synthetic library covering the human SRC-UD (amino acids 6–86), comprising 1,539 amino acid substitutions, was generated by GenScript and cloned into the retroviral pMX vector. Library composition was assessed by next-generation sequencing (NGS) before functional screening. Pooled retroviral particles were produced at the Vectorology platform (Montpellier), and HCT116 and SW620 cells were infected at a multiplicity of infection (MOI) of 5.

Two days after infection, cells were diluted (0.1%) and cultured for 12–15 days to allow clonal expansion. GFP expression was monitored to assess transduction efficiency. Total RNA was extracted using the RNeasy Plus Mini Kit (Qiagen), and cDNA was synthesized from 100 ng RNA using the SuperScript VILO kit (Invitrogen). The SRC-UD region was amplified using Pfu DNA polymerase and specific primers described in the Supporting Methods. Purified PCR products were subjected to NGS at the iGenSeq facility (ICM, Paris). Input library and post-selection variant frequencies were compared. Each condition included two culture dishes, with two technical sequencing replicates per dish, and the complete experiment was independently repeated four times (n = 4). Sequencing data were analyzed using the mutscan R package (v0.2.37; Soneson et al., 2023). Variant enrichment or depletion was quantified using the calculateRelativeFC() function with the edgeR method ^[78]^. Variants with an FDR < 0.05 and |log₂FC| > 1 were considered significant and classified as gain-of-function or loss-of-function variants based on their enrichment or depletion, respectively. Additional sequencing and bioinformatic analysis parameters are provided in the Supporting Methods. Raw next-generation sequencing (NGS) data generated in the deep mutational scanning experiments have been deposited in the European Nucleotide Archive (ENA) under accession number PRJEB131175 (https://www.ebi.ac.uk/ena/browser/view/PRJEB131175). The DMS datasets are provided as Supplementary data 1.

### 4.5. Colony, colonosphere, and tumoroid formation assays

#### Clonogenic assays

HCT116 and SW620 cells expressing the indicated SRC constructs or mock controls were seeded at a density of 400 cells per well in six-well plates and cultured for 7-10 days in medium containing 1% FCS. Where indicated, cells were treated from day 1 with eltrombopag (Sigma-Aldrich, #SML3182), ledipasvir (MedChemExpress, #HY-15602), or daclatasvir (MedChemExpress, #HY-10466), each at 10 µM, or with vehicle (DMSO). Colonies were imaged using an Odyssey M Imaging System (LI-COR), and colony number and area were quantified using Image Studio 6.4 and Fiji software, respectively.

For colonosphere formation, single-cell suspensions were seeded at 100 cells/well in ultra-low-attachment 96-well plates (Corning, #3474) containing 100 µL DMEM/F12. Cells were treated with the indicated compounds or vehicle, and colonospheres (diameter ≥50 µm) were quantified after seven days using ImageXpress Pico and ImageJ. ^[9]^.

Tumoroid formation assays were performed as previously described ^[9,41]^. 2 000 - 5 000 human CRC cells were resuspended in Advanced DMEM/F12 supplemented with 1% Penstrep, 2mM L-glutamine, N-2 and Matrigel (Corning) (1:2 ratio) prior to plating in 24-well plates. After polymerization of Matrigel, 0.5 mL Advanced DMEM/F12 supplemented with EGF (20 ng/ml, Biotechne) and FGF (10 ng/ml, Biotechne) was added. Tumoroids were cultured at 37°C and 5% CO2 in a humidified incubator in the presence of the indicated treatments. Tumoroid formation was assessed after seven days using ImageJ.

### 4.6. Protein expression and purification

Recombinant USH3 (residues 2–150) and full-length SRC (WT, ΔN and ΔC) were expressed in E. coli, with isotopic labeling where indicated. Proteins were purified by affinity and size-exclusion chromatography, with additional construct-specific purification steps as described in the Supporting Methods.

### 4.7. NMR spectroscopy

Backbone ¹H–¹⁵N BEST-TROSY spectra of USH3 and full-length SRC constructs were acquired at 15 °C using Bruker spectrometers equipped with TCI cryoprobes. Sample preparation and acquisition parameters are provided in the Supporting Methods.

Methionine methyl ¹H–¹³C spectra were acquired at 25 °C using SOFAST-methyl-TROSY ^[39,67]^. Spectra were processed using TopSpin and analyzed using CcpNmr Analysis ^[68]^. Combined chemical shift perturbations were calculated as described ^[69]^; acquisition and analysis parameters are detailed in the Supporting Methods.

### 4.8. In vitro kinase assays

SRC catalytic activity was measured using the fluorescence-based PhosphoSens assay (AssayQuant Technologies, CSKS-AQT0104) after activation of purified SRC constructs (WT, ΔN and ΔC).

Kinase reactions were monitored at 30 °C using a Synergy H1 microplate reader, with 1 µM eltrombopag or vehicle (5% DMSO) where indicated. All reactions were performed in triplicate. Reaction conditions are provided in the Supporting Methods.

Initial velocities were determined from baseline-corrected fluorescence time courses by nonlinear fitting to a single-exponential function using SciPy. Uncertainties were estimated by error propagation from the covariance matrix of fitted parameters. Detailed kinetic analysis procedures are provided in the Supporting Methods.

### 4.9. Optogenetic analysis and invasion assays

Optogenetic SRC constructs were generated by C-terminal fusion to CRY2-mCherry ^[43]^. MDCK cells were transiently transfected using Lipofectamine 2000 and imaged by live-cell TIRF microscopy. Recruitment and invadosome formation were monitored at 10-s and 30-s intervals, respectively, as detailed in the Supporting Methods.

OptoSRC recruitment was quantified in individual cells using the ratio of maximum to minimum fluorescence intensity, allowing normalization for potential difference in term levels of expression between cells. Invadosome formation was assessed by quantifying characteristic basal fluorescence rings in time-lapse sequences and normalizing their number to the number of transfected cells.

Cell invasion was evaluated using Transwell inserts (Corning) coated with Matrigel (Corning, 0.8 μg/ml). Cells (5 × 10⁴/insert) were seeded in the upper chamber under the indicated treatment conditions, with DMEM containing 10% FBS in the lower chamber as chemoattractant. Cells (5 × 10⁴ per insert) were seeded in the upper chamber under the indicated treatment conditions, with DMEM containing 10% FBS in the lower chamber as a chemoattractant. After 24 h, cells that had invaded through the Matrigel-coated membrane were imaged on the lower surface of the membrane using an EVOS FL Cell Imaging System at 1.25× magnification and quantified using ImageJ software (National Institutes of Health).^[12,32]^.

### 4.10. In vivo tumor-initiating assay

Cells were maintained under colonosphere-forming conditions for three successive rounds and subsequently treated overnight with eltrombopag (5 µM). Following dissociation with Accumax, 500 cells were resuspended in 50% Matrigel and injected subcutaneously into 7-week-old immunodeficient mice (NOD-Prkdc^scid^-Il2rg^tm1^/Rj; Janvier Labs), as previously described ^[9]^. Tumor development was monitored every two days. Tumors were collected 21 days after inoculation and weighed. Animal experiments were performed in accordance with European Community guidelines (Directive 2010/63/EU) and approved by the French National Committee for Animal Experimentation (APAFIS #35916-2022031511382008). Animals were housed in an accredited institutional facility (F3417216). ^[8]^.

### 4.11. Biochemistry and phospho-RTK profiling

Immunoprecipitation and immunoblotting were performed as previously described ^[12,27,32]^. Briefly, cells were lysed in HEPES-based buffer containing protease and phosphatase inhibitors. For immunoprecipitation, 1 mg total protein was used. Immunoprecipitates or whole-cell lysates (10–20 µg) were separated by SDS-PAGE, transferred onto PVDF-LF membranes, and probed with the indicated antibodies (Supporting Methods). Protein detection and quantification were performed using fluorescence with Odyssey M imaging system using Image Studio 6.2.

For SRC self-association assays, HEK293T cells were co-transfected with FLAG- and Myc-tagged SRC constructs. FLAG-tagged proteins were immunoprecipitated using anti-FLAG magnetic beads, and co-immunoprecipitated Myc-SRC was detected by immunoblotting ^[27]^.

Phospho-RTK profiling was performed as described ^[32]^ using the Proteome Profiler array (R&D Systems), according to the manufacturer’s instructions. Briefly, 300 µg of total protein was incubated with array membranes overnight at 4 °C. Signals were detected by chemiluminescence, quantified using Image Studio, normalized to internal reference spots, and expressed relative to SRC-WT cells (100%).

### 4.12. Immunofluorescence and proximity ligation assays

Proximity ligation assays (PLA) were performed as previously described ^[27]^ using the Duolink In Situ PLA kit (Sigma-Aldrich). Briefly, HEK293T cells grown on glass coverslips were co-transfected with the indicated FLAG- and Myc-tagged SRC constructs or empty vectors (mock). After 48 h, cells were fixed and permeabilized with 4% paraformaldehyde and 0.5% Triton X-100 for 30 min. Coverslips were incubated in Duolink Blocking Solution for 1 h at 37 °C, followed by incubation with primary antibodies diluted in Duolink Antibody Diluent for 1 h at room temperature. After washing, cells were incubated with PLUS and MINUS PLA probes (1:5 dilution) for 1 h at 37 °C. Ligation and amplification reactions were performed for 30 and 100 min, respectively, at 37 °C. Coverslips were mounted using Duolink In Situ Mounting Medium containing DAPI.

Fluorescence images were acquired using a Leica DM6 B upright fluorescence microscope equipped with a 63× oil-immersion objective and LAS X software, or a Zeiss LSM 980 Airyscan 2 confocal microscope equipped with oil-immersion objectives and ZEN software. Images were processed using Fiji (https://fiji.sc/) for fluorescence signal segmentation and quantification. The total PLA fluorescence signal was quantified and normalized to the number of DAPI-positive nuclei in each image.

For subcellular localization analysis, fluorescence intensity profiles were obtained along lines drawn from the plasma membrane towards the cell interior. Profiles were aligned relative to the manually identified plasma membrane (position 0). Data were plotted and statistically analyzed using GraphPad Prism.

Tumor immunofluorescence. Tumors were fixed, embedded in paraffin, and sectioned at 4 µm. Sections were deparaffinized through successive xylene and ethanol baths. Antigen retrieval was performed by heating sections in 10 mM sodium citrate buffer (pH 6.4) for 20 min. Non-specific binding was blocked with TBS containing 2% serum and 0.1% Triton X-100. Sections were incubated overnight at 4 °C with the indicated primary antibodies: anti-phospho-EPHA2 (pY588, 1:200), anti-EPHB2 (1:200), anti-phospho-SRC (pY419, 1:500), and anti-SRC (1:200). Sections were subsequently incubated with fluorescently labeled secondary antibodies (Alexa Fluor 488-conjugated anti-rabbit and Cy3-conjugated anti-mouse antibodies, both at 1:500), counterstained with Hoechst, and mounted using an aqueous mounting medium (Sigma-Aldrich). Images were acquired from five randomly selected fields per tumor using a Zeiss fluorescence microscope and ZEN software. Fluorescence signals were quantified using Fiji and normalized to the number of nuclei identified by segmentation of Hoechst staining. Relative phosphorylation levels were calculated as pEPHB2/EPHB2 and pSFK/SRC ratios.

### 4.13. Statistical analysis

Statistical analyses were performed using GraphPad Prism (version 11.1) or R. Data are presented as mean ± SEM, mean ± SD, box plots, or violin plots, as indicated in the figure legends. Normality was assessed using the Shapiro–Wilk test. Comparisons between two groups were performed using an unpaired two-tailed Student’s t-test, whereas comparisons involving two experimental factors were performed using two-way analysis of variance (ANOVA) followed by Šídák’s multiple comparisons test, as appropriate. Kaplan–Meier curves were compared using the log-rank (Mantel–Cox) test. For normalized data, values were calculated within each independent experiment relative to the indicated reference condition. The numbers of independent experiments, biological samples, and individual measurements, together with the statistical tests used, are specified in the corresponding figure legends. Statistical significance was defined as *P* < 0.05. Significance levels are indicated as follows: \**P* < 0.05, \*\**P* < 0.01, \*\*\**P* < 0.001, and \*\*\*\**P* < 0.0001; ns, not significant.

## Author Contributions

Conceptualization: M.P. and S.R. Methodology: K.S., Y.B., M.P., and S.R. Investigation: K.S., Y.B., E.F., A.F., Z.H., M.Y., P.G., G.S., and A.S. Formal analysis: K.S., M.M., J.C., Z.H., M.Y., and A.F. Visualization: K.S. Supervision: J.C., D.B., O.D., M.P., and S.R. Project administration: S.R. Funding acquisition: S.R. Writing, original draft: S.R. and M.P. Writing-review & editing: All authors. M.P. and S.R. contributed equally to this work.

## Acknowledgements

We thank Julie Pannequin for providing patient-derived CRC cell models, Guillaume Bossis foro KG1 leukemic cells, Yannick Marie and the iGenSeq sequencing facility (Paris Brain Institute, ICM) for next-generation sequencing, Richard Zhang and Akira Yang (GenScript) for their assistance with the generation of the SRC-UD mutant library, and Céline Lemmeres and the Montpellier Vectorology facility (IGF) for retroviral production, Timo PAMBOU for technical help. We acknowledge Montpellier Ressources Imagerie (MRI), the MicroCell imaging facility (IAB, Grenoble), the Réseau d’Histologie Expérimentale de Montpellier (RHEM), and the IGMM animal facility for technical support. We also acknowledge the NMR resources and technical support provided by the Barcelona node (LRB, CCiTUB, University of Barcelona) of the Spanish ICTS Red de Laboratorios de RMN de Biomoléculas (R-LRB). This work was supported by the Agence Nationale de la Recherche (ANR-21-CE13-0011-01) and the Ligue Nationale Contre le Cancer (Équipe Labellisée Ligue 2020) to S.R. During the preparation of this manuscript, the authors used ChatGPT (OpenAI, 2026) to assist in refining the scientific writing, improving readability, and restructuring selected sections of the manuscript. All AI-assisted content was critically reviewed, revised, and validated by the authors, who take full responsibility for the accuracy, scientific integrity, and conclusions of the work.

## Ethics Statement

All animal experiments were conducted in accordance with institutional guidelines, French national regulations, and European Directive 2010/63/EU. Animal experimental protocols were approved by the French National Committee for Animal Experimentation (APAFIS #35916-2022031511382008). Animals were housed in an accredited institutional animal facility (F3417216).

## Data Availability Statement

The data that support the findings of this study are available in the article and its Supporting Information. The raw next-generation sequencing (NGS) data generated for the deep mutational scanning experiments have been deposited in the European Nucleotide Archive (ENA) under accession number PRJEB131175 (https://www.ebi.ac.uk/ena/browser/view/PRJEB131175).

## REFERENCES

1. S. M. Thomas, and J. S. Brugge, “Cellular Functions Regulated by Src Family Kinases,” Annual Review of Cell and Developmental Biology 13 (1997): 513–609, 10.1146/annurev.cellbio.13.1.513.

2. J. M. Summy, and G. E. Gallick, “Src Family Kinases in Tumor Progression and Metastasis,” Cancer Metastasis Reviews 22, no. 4 (2003): 337–358, 10.1023/a:1023772912750.

3. T. J. Yeatman, “A Renaissance for SRC,” Nature Reviews Cancer 4, no. 6 (2004): 470–480, 10.1038/nrc1366.

4. A. Sirvent, C. Benistant, and S. Roche, “Oncogenic Signaling by Tyrosine Kinases of the SRC Family in Advanced Colorectal Cancer,” American Journal of Cancer Research 2, no. 4 (2012): 357–371.

5. A. Sirvent, R. Mevizou, D. Naim, M. Lafitte, and S. Roche, “Src Family Tyrosine Kinases in Intestinal Homeostasis, Regeneration and Tumorigenesis,” Cancers 12, no. 8 (2020), 10.3390/cancers12082014.

6. J. B. Cordero, R. A. Ridgway, N. Valeri, et al., “C-Src Drives Intestinal Regeneration and Transformation,” The EMBO journal 33, no. 13 (2014): 1474–1491, 10.1002/embj.201387454.

7. M. Yang, T. B. Davis, L. Pflieger, et al., “An Integrative Gene Expression Signature Analysis Identifies CMS4 KRAS-Mutated Colorectal Cancers Sensitive to Combined MEK and SRC Targeted Therapy,” BMC cancer 22, no. 1 (2022): 256, 10.1186/s12885-022-09344-3.

8. R. B. Irby, W. Mao, D. Coppola, et al., “Activating SRC Mutation in a Subset of Advanced Human Colon Cancers,” Nature Genetics 21, no. 2 (1999): 187–190, 10.1038/5971.

9. J. Nguyen, M. Lafitte, M. Barbery, et al., “Progastrin Promotes Colorectal Cancer Stem Cell-Like Properties via the Receptor PZR,” *Advanced Science (Weinheim*, *Baden-Wurttemberg*, Germany) 12, no. 38 (2025): e02136, 10.1002/advs.202502136.

10. C. Oneyama, T. Hikita, K. Enya, et al., “The Lipid Raft-Anchored Adaptor Protein Cbp Controls the Oncogenic Potential of c-Src,” Molecular Cell 30, no. 4 (2008): 426–436, 10.1016/j.molcel.2008.03.026.

11. A. Sirvent, C. Bénistant, J. Pannequin, et al., “Src Family Tyrosine Kinases-Driven Colon Cancer Cell Invasion Is Induced by Csk Membrane Delocalization,” Oncogene 29, no. 9 (2010): 1303–1315, 10.1038/onc.2009.450.

12. C. Naudin, A. Sirvent, C. Leroy, et al., “SLAP Displays Tumour Suppressor Functions in Colorectal Cancer via Destabilization of the SRC Substrate EPHA2,” Nature Communications 5 (2014): 3159, 10.1038/ncomms4159.

13. A. I. Daud, S. S. Krishnamurthi, M. N. Saleh, et al., “Phase I Study of Bosutinib, a Src/Abl Tyrosine Kinase Inhibitor, Administered to Patients with Advanced Solid Tumors,” Clinical Cancer Research: An Official Journal of the American Association for Cancer Research 18, no. 4 (2012): 1092–1100, 10.1158/1078-0432.CCR-11-2378.

14. C. M. Parseghian, N. U. Parikh, J. Y. Wu, et al., “Dual Inhibition of EGFR and C-Src by Cetuximab and Dasatinib Combined with FOLFOX Chemotherapy in Patients with Metastatic Colorectal Cancer,” Clinical Cancer Research: An Official Journal of the American Association for Cancer Research 23, no. 15 (2017): 4146–4154, 10.1158/1078-0432.CCR-16-3138.

15. S. M. Reddy, S. Kopetz, J. Morris, et al., “Phase II Study of Saracatinib (AZD0530) in Patients with Previously Treated Metastatic Colorectal Cancer,” Investigational New Drugs 33, no. 4 (2015): 977–984, 10.1007/s10637-015-0257-z.

16. K. Ng, J. Tabernero, J. Hwang, et al., “Phase II Study of Everolimus in Patients with Metastatic Colorectal Adenocarcinoma Previously Treated with Bevacizumab-, Fluoropyrimidine-, Oxaliplatin-, and Irinotecan-Based Regimens,” Clinical Cancer Research: An Official Journal of the American Association for Cancer Research 19, no. 14 (2013): 3987–3995, 10.1158/1078-0432.CCR-13-0027.

17. Y. Su, K. Zhu, J. Wang, et al., “Advancing Src Kinase Inhibition: From Structural Design to Therapeutic Innovation - A Comprehensive Review,” European Journal of Medicinal Chemistry 287 (2025): 117369, 10.1016/j.ejmech.2025.117369.

18. T. J. Boggon, and M. J. Eck, “Structure and Regulation of Src Family Kinases,” Oncogene 23, no. 48 (2004): 7918–7927, 10.1038/sj.onc.1208081.

19. R. S. Gormal, R. Martinez-Marmol, A. J. Brooks, and F. A. Meunier, “Location, Location, Location: Protein Kinase Nanoclustering for Optimised Signalling Output,” eLife 13 (2024): e93902, 10.7554/eLife.93902.

20. T. P. López-Palacios, and J. L. Andersen, “Kinase Regulation by Liquid-Liquid Phase Separation,” Trends in Cell Biology 33, no. 8 (2023): 649–666, 10.1016/j.tcb.2022.11.009.

21. H.-Y. Wang, S. H. Chan, S. Dey, et al., “Coupling of Protein Condensates to Ordered Lipid Domains Determines Functional Membrane Organization,” Science Advances 9, no. 17 (2023): eadf6205, 10.1126/sciadv.adf6205.

22. X. Su, J. A. Ditlev, E. Hui, et al., “Phase Separation of Signaling Molecules Promotes T Cell Receptor Signal Transduction,” Science 352, no. 6285 (2016): 595–599, 10.1126/science.aad9964.

23. D. Gonzalez-Martinez, T. R. Mumford, D. Wilde, et al., “Low-Order Assemblies Drive Oncogenic RTK Fusion Signalling without Condensation,” Nature Cell Biology (2026), 10.1038/s41556-026-02112-6.

24. A.-L. Le Roux, M. A. Busquets, F. Sagués, and M. Pons, “Kinetics Characterization of C-Src Binding to Lipid Membranes: Switching from Labile to Persistent Binding,” Colloids and Surfaces. B, Biointerfaces 138 (2016): 17–25, 10.1016/j.colsurfb.2015.11.013.

25. D. S. Spassov, A. Ruiz-Saenz, A. Piple, and M. M. Moasser, “A Dimerization Function in the Intrinsically Disordered N-Terminal Region of Src,” Cell Reports 25, no. 2 (2018): 449–463.e4, 10.1016/j.celrep.2018.09.035.

26. A.-L. Le Roux, I.-L. Mohammad, B. Mateos, et al., “A Myristoyl-Binding Site in the SH3 Domain Modulates c-Src Membrane Anchoring,” iScience 12 (2019): 194–203, 10.1016/j.isci.2019.01.010.

27. I.-L. Mohammad, M. I. Giannotti, E. Fourgous, et al., “Lipid-Driven Src Self-Association Modulates Its Transformation Capacity,” Life Science Alliance 8, no. 5 (2025): e202403019, 10.26508/lsa.202403019.

28. A.-L. Le Roux, B. Castro, E. T. Garbacik, M. F. Garcia Parajo, and M. Pons, “Single Molecule Fluorescence Reveals Dimerization of Myristoylated Src N-Terminal Region on Supported Lipid Bilayers,” ChemistrySelect 1, no. 4 (2016): 642–647, 10.1002/slct.201600117.

29. E. Aponte, M. Lafitte, A. Sirvent, et al., “Regulation of Src Tumor Activity by Its N-Terminal Intrinsically Disordered Region,” bioRxiv (2021): 2021.05.10.443360, 10.1101/2021.05.10.443360.

30. I. Amata, M. Maffei, and M. Pons, “Phosphorylation of Unique Domains of Src Family Kinases,” Frontiers in Genetics 5 (2014): 181, 10.3389/fgene.2014.00181.

31. M. Arbesú, M. Maffei, T. N. Cordeiro, et al., “The Unique Domain Forms a Fuzzy Intramolecular Complex in Src Family Kinases,” Structure (London, England: 1993) 25, no. 4 (2017): 630–640.e4, 10.1016/j.str.2017.02.011.

32. E. Aponte, M. Lafitte, A. Sirvent, et al., “Regulation of Src Tumor Activity by Its N-Terminal Intrinsically Disordered Region,” Oncogene 41, no. 7 (2022): 960–970, 10.1038/s41388-021-02092-x.

33. P. E. Wright, and H. J. Dyson, “Intrinsically Disordered Proteins in Cellular Signalling and Regulation,” Nature Reviews. Molecular Cell Biology 16, no. 1 (2015): 18–29, 10.1038/nrm3920.

34. R. B. Berlow, H. J. Dyson, and P. E. Wright, “Expanding the Paradigm: Intrinsically Disordered Proteins and Allosteric Regulation,” Journal of Molecular Biology 430, no. 16 (2018): 2309–2320, 10.1016/j.jmb.2018.04.003.

35. M. Maffei, M. Arbesú, A.-L. Le Roux, I. Amata, S. Roche, and M. Pons, “The SH3 Domain Acts as a Scaffold for the N-Terminal Intrinsically Disordered Regions of c-Src,” Structure (London, England: 1993) 23, no. 5 (2015): 893–902, 10.1016/j.str.2015.03.009.

36. Y. Pérez, M. Maffei, A. Igea, et al., “Lipid Binding by the Unique and SH3 Domains of C-Src Suggests a New Regulatory Mechanism,” Scientific Reports 3 (2013): 1295, 10.1038/srep01295.

37. D. M. Fowler, and S. Fields, “Deep Mutational Scanning: A New Style of Protein Science,” Nature Methods 11, no. 8 (2014): 801–807, 10.1038/nmeth.3027.

38. C. Leroy, C. Fialin, A. Sirvent, et al., “Quantitative Phosphoproteomics Reveals a Cluster of Tyrosine Kinases That Mediates SRC Invasive Activity in Advanced Colon Carcinoma Cells,” Cancer Research 69, no. 6 (2009): 2279–2286, 10.1158/0008-5472.CAN-08-2354.

39. A. Fernández, M. Gairí, M. T. González, and M. Pons, “A Fast Method to Monitor Tyrosine Kinase Inhibitor Mechanisms,” Journal of Medicinal Chemistry 67, no. 22 (2024): 20571–20579, 10.1021/acs.jmedchem.4c02042.

40. F. Hochgräfe, L. Zhang, S. A. O’Toole, et al., “Tyrosine Phosphorylation Profiling Reveals the Signaling Network Characteristics of Basal Breast Cancer Cells,” Cancer Research 70, no. 22 (2010): 9391–9401, 10.1158/0008-5472.CAN-10-0911.

41. D. Naim, Z. Houhou, F. Cauchois, et al., “Slap Restricts Oncogenic Src-Family Kinase Signaling to Maintain Colonic Epithelial Homeostasis,” eLife 15 (2026): RP110324, 10.7554/eLife.110324.

42. A. Sirvent, S. Urbach, and S. Roche, “Contribution of Phosphoproteomics in Understanding SRC Signaling in Normal and Tumor Cells,” Proteomics 15, nos. 2–3 (2015): 232–244, 10.1002/pmic.201400162.

43. A. Kerjouan, C. Boyault, C. Oddou, et al., “Control of SRC Molecular Dynamics Encodes Distinct Cytoskeletal Responses by Specifying Signaling Pathway Usage,” Journal of Cell Science 134, no. 2 (2021), 10.1242/jcs.254599.

44. S. Linder, P. Cervero, R. Eddy, and J. Condeelis, “Mechanisms and Roles of Podosomes and Invadopodia,” Nature Reviews. Molecular Cell Biology 24, no. 2 (2023): 86–106, 10.1038/s41580-022-00530-6.

45. G. Iruela, A. Fernández, A. Sagar, F. J. Carvajal, P. Bernadó, and M. Pons, “A FRET-Based Biosensor for the Src N-Terminal Regulatory Element,” Biosensors 12, no. 2 (2022): 96, 10.3390/bios12020096.

46. T. Kühne, and P. Imbach, “Eltrombopag: An Update on the Novel, Non-Peptide Thrombopoietin Receptor Agonist for the Treatment of Immune Thrombocytopenia,” Annals of Hematology 89 *Suppl 1* (2010): 67–74, 10.1007/s00277-010-0953-x.

47. B. Mezquita, M. Reyes-Farias, and M. Pons, “FDA-Approved Antivirals Ledipasvir and Daclatasvir Downregulate the Src-EPHA2-Akt Oncogenic Pathway in Colorectal and Triple-Negative Breast Cancer Cells,” Biomedicine & Pharmacotherapy = Biomedecine & Pharmacotherapie 179 (2024): 117325, 10.1016/j.biopha.2024.117325.

48. A. Zeuner, M. Todaro, G. Stassi, and R. De Maria, “Colorectal Cancer Stem Cells: From the Crypt to the Clinic,” Cell Stem Cell 15, no. 6 (2014): 692–705, 10.1016/j.stem.2014.11.012.

49. M. R. Byun, J.-H. Hwang, A. R. Kim, et al., “SRC Activates TAZ for Intestinal Tumorigenesis and Regeneration,” Cancer Letters 410 (2017): 32–40, 10.1016/j.canlet.2017.09.003.

50. F. Grillet, E. Bayet, O. Villeronce, et al., “Circulating Tumour Cells from Patients with Colorectal Cancer Have Cancer Stem Cell Hallmarks in Ex Vivo Culture,” Gut 66, no. 10 (2017): 1802–1810, 10.1136/gutjnl-2016-311447.

51. E. Batlle, J. T. Henderson, H. Beghtel, et al., “Beta-Catenin and TCF Mediate Cell Positioning in the Intestinal Epithelium by Controlling the Expression of EphB/ephrinB,” Cell 111, no. 2 (2002): 251–263, 10.1016/s0092-8674(02)01015-2.

52. J. Holmberg, M. Genander, M. M. Halford, et al., “EphB Receptors Coordinate Migration and Proliferation in the Intestinal Stem Cell Niche,” Cell 125, no. 6 (2006): 1151–1163, 10.1016/j.cell.2006.04.030.

53. M. Genander, M. M. Halford, N.-J. Xu, et al., “Dissociation of EphB2 Signaling Pathways Mediating Progenitor Cell Proliferation and Tumor Suppression,” Cell 139, no. 4 (2009): 679–692, 10.1016/j.cell.2009.08.048.

54. J. M. Jenkins, D. Williams, Y. Deng, et al., “Phase 1 Clinical Study of Eltrombopag, an Oral, Nonpeptide Thrombopoietin Receptor Agonist,” Blood 109, no. 11 (2007): 4739–4741, 10.1182/blood-2006-11-057968.

55. C. L. Erickson-Miller, E. Delorme, S.-S. Tian, et al., “Preclinical Activity of Eltrombopag (SB-497115), an Oral, Nonpeptide Thrombopoietin Receptor Agonist,” Stem Cells 27, no. 2 (2009): 424–430, 10.1634/stemcells.2008-0366.

56. M. L. Lozano, C. Segú-Vergés, M. Coma, et al., “Elucidating the Mechanism of Action of the Attributed Immunomodulatory Role of Eltrombopag in Primary Immune Thrombocytopenia: An In Silico Approach,” International Journal of Molecular Sciences 22, no. 13 (2021): 6907, 10.3390/ijms22136907.

57. M. Roth, B. Will, G. Simkin, et al., “Eltrombopag Inhibits the Proliferation of Leukemia Cells via Reduction of Intracellular Iron and Induction of Differentiation,” Blood 120, no. 2 (2012): 386–394, 10.1182/blood-2011-12-399667.

58. E. Gibiansky, J. Zhang, D. Williams, Z. Wang, and D. Ouellet, “Population Pharmacokinetics of Eltrombopag in Healthy Subjects and Patients with Chronic Idiopathic Thrombocytopenic Purpura,” Journal of Clinical Pharmacology 51, no. 6 (2011): 842–856, 10.1177/0091270010375427.

59. E. M. Rogers, S. C. Allred, and M. Peifer, “Abelson Kinase’s Intrinsically Disordered Region Plays Essential Roles in Protein Function and Protein Stability,” Cell communication and signaling: CCS 19, no. 1 (2021): 27, 10.1186/s12964-020-00703-w.

60. T. Gregor, M. K. Bosakova, A. Nita, et al., “Elucidation of Protein Interactions Necessary for the Maintenance of the BCR-ABL Signaling Complex,” Cellular and molecular life sciences: CMLS 77, no. 19 (2020): 3885–3903, 10.1007/s00018-019-03397-7.

61. D. Duan, W. Lyu, P. Chai, et al., “Abl2 Repairs Microtubules and Phase Separates with Tubulin to Promote Microtubule Nucleation,” Current biology: CB 33, no. 21 (2023): 4582–4598.e10, 10.1016/j.cub.2023.09.018.

62. N. E. Lea, and L. B. Case, “Kinase Condensates Enrich ATP and Trigger Autophosphorylation,” Cell Reports 45, no. 6 (2026): 117459, 10.1016/j.celrep.2026.117459.

63. A. D. Fenton, and J. K. Chung, “Membrane-Dependent Assembly of Bruton’s Tyrosine Kinase Mediated by the Proline-Rich Region and SH3 Domain,” Protein Science: A Publication of the Protein Society 34, no. 8 (2025): e70213, 10.1002/pro.70213.

64. Y. Wen, and J. Ma, “Phase Separation Drives the Formation of Biomolecular Condensates in the Immune System,” Frontiers in Immunology 13 (2022): 986589, 10.3389/fimmu.2022.986589.

65. C. Guzmán, M. Šolman, A. Ligabue, et al., “The Efficacy of Raf Kinase Recruitment to the GTPase H-Ras Depends on H-Ras Membrane Conformer-Specific Nanoclustering,” The Journal of Biological Chemistry 289, no. 14 (2014): 9519–9533, 10.1074/jbc.M113.537001.

66. M. Šolman, A. Ligabue, O. Blaževitš, et al., “Specific Cancer-Associated Mutations in the Switch III Region of Ras Increase Tumorigenicity by Nanocluster Augmentation,” eLife 4 (2015): e08905, 10.7554/eLife.08905.

67. C. Amero, P. Schanda, M. A. Durá, et al., “Fast Two-Dimensional NMR Spectroscopy of High Molecular Weight Protein Assemblies,” Journal of the American Chemical Society 131, no. 10 (2009): 3448–3449, 10.1021/ja809880p.

68. S. P. Skinner, R. H. Fogh, W. Boucher, T. J. Ragan, L. G. Mureddu, and G. W. Vuister, “CcpNmr AnalysisAssign: A Flexible Platform for Integrated NMR Analysis,” Journal of biomolecular NMR 66, no. 2 (2016): 111–124, 10.1007/s10858-016-0060-y.

69. M. P. Williamson, “Using Chemical Shift Perturbation to Characterise Ligand Binding,” Progress in Nuclear Magnetic Resonance Spectroscopy 73 (2013): 1–16, 10.1016/j.pnmrs.2013.02.001.

