## supporting information for "An intrinsically disordered molecular switch controls SRC self-association, oncogenic signaling, and therapeutic vulnerability"


### Supporting methods

#### S1. Reagents and antibodies

**Primary antibodies for immunoblotting and imaging.** Mouse anti-SRC (clone 327, in-house; WB 1:1000, IF 1:500); rabbit anti-phospho-SRC Tyr416 (Cell Signaling Technology; WB and IF 1:1000); anti-phosphotyrosine 4G10 (in-house; WB 1:50); rabbit anti-phosphotyrosine P100 (Cell Signaling Technology; IF 1:1000); mouse anti-EPHB2 (Invitrogen; WB 1:1000, IF 1:500); rabbit anti-phospho-EPHA2 Tyr588 and anti-EPHA2 Tyr594 (Cell Signaling Technology; WB 1:1000 each); rabbit anti-EGFR Tyr845 (Cell Signaling Technology; WB 1:1000), mouse anti-FLAG M2 (Invitrogen; WB 1:1000, IF 1:500); mouse anti-Myc (Cell Signaling Technology; WB 1:1000, IF 1:500); mouse anti-FLAG (Sigma-Aldrich, F3165; 1:500); rabbit anti-FLAG (Sigma-Aldrich, F7425; 1:250); mouse anti-Myc (Cell Signaling Technology, clone 9B11; 1:500). Secondary antibodies. Goat anti-rabbit and anti-mouse IgG (Cell Signaling Technology; WB 1:400 each); goat anti-rabbit 680 and goat anti-mouse 800 conjugates (Jackson; WB 1:20,000 each); goat anti-mouse Cy3 (Jackson; IF 1:500); goat anti-rabbit Alexa Fluor 488 (Thermo Fisher Scientific; IF 1:500).

#### S2. Cell culture

Mycoplasma testing was performed using the MycoAlert Mycoplasma Detection Kit (Lonza, #LT07-318). MDCK epithelial cells used for optogenetic experiments were maintained in high-glucose DMEM supplemented with GlutaMAX (Gibco, Thermo Fisher Scientific), 10% fetal bovine serum (FBS), and 1% penicillin/streptomycin.

#### S3. Plasmids, transfection and retroviral infection

Site-directed mutagenesis kit catalogue number: #200521 (Agilent Technologies). The following oligonucleotide pairs were used (original oligonucleotide identifiers retained):
SRC-Δ19–51: OL857 (hSrc del 21 R), 5′-GGGCTCCAGGCTGCGGCGCCGC-3′; OL859 (hSrc del 50 F), 5′-AGCGCGGCCTTCGCCCCCGCGG-3′.
SRC-ΔN: OL858 (hSrc del 30 R), 5′-CCCGCCAGCGCCGTGCACGTTC-3′; OL859 (hSrc del 50 F), 5′-AGCGCGGCCTTCGCCCCCGCGG-3′.
SRC-ΔC: OL910 (hSrc del 51 R), 5′-GGGGCCGCGGTGGCCGTCGGCCGAGG-3′;

OL911 (hSrc del 85 F), 5′-GTGACCACCTTTGTGGCCCTCTATGAC-3′.
SRC expression was subsequently assessed by immunoblotting.

Retroviral particles were produced as follows. $1 \times 10^6$ HEK293T cells were seeded in 100-mm dishes and transfected using JetPEI with 7 µg of total plasmid DNA, consisting of 5 µg of the plasmid of interest, 1 µg of p57gp-Gag-Pol MMLV, and 1 µg of pCSIG-Env-VSVG. Transfections were performed using 14 µL of JetPEI in 1 mL of 150 mM NaCl, according to the manufacturer's instructions. At 40 h post-transfection, $2 \times 10^5$ HCT116 or SW620 cells were seeded in six-well plates and infected with the resulting retroviral supernatants in the presence of polybrene (8 µg/mL).

### S4. Deep mutational scanning and bioinformatic analysis

The library contained 19 substitutions per position, assembled at similar concentrations. The supplier reported a probability of identifying individual variants exceeding 85%. A volume of 1.5 µL of cDNA was then used as the template for PCR amplification of the SRC-UD-encoding region using Pfu DNA polymerase. Two PCR primer combinations were used to amplify the target region:

PCR mix 1: forward primer Src ampli NGS F1 (5′-AAGACTCGGCAGCATCTCCACCAGTACCCTTCACCatgggtagcaac-3′) and reverse primer Src ampli NGS R5 (5′-GCGATCGTCACTGTTCTCCAcatagtcatagagggccac-3′).

PCR mix 2: forward primer Src ampli NGS F2 (5′-AAGACTCGGCAGCATCTCCACGGATCCAGTACCCTTCACCatgggtagc-3′) and reverse primer Src ampli NGS R5 (5′-GCGATCGTCACTGTTCTCCAcatagtcatagagggccac-3′).

The resulting PCR amplicons were purified by agarose gel extraction using the QIAquick PCR & Gel Cleanup Kit (Qiagen), according to the manufacturer's instructions.

Bioinformatic analysis. Sequencing data were analyzed using the R package MutScan (version 0.2.37). Conserved sequences flanking the region of interest, corresponding to primer-derived sequences incorporated into the reference sequence and, where applicable, additional non-mutated nucleotides within the target sequence, were defined as fixed regions for the analysis. The primer sequences used were OL693 (5′-CCAGTACCCTTCACCATGGGTAGCAACAAG-3′), OL694 (5′-CGGATCCAGTACCCTTCACCATGGGTAGCAACAAG-3′), and OL702 (5′-CATAGTCATAGAGGGCCAC-3′). Fixed regions were defined according to the primer pair used for each sample. These conserved sequences were used to estimate sequencing error rates and background noise. The variable SRC region was defined as a 252-nucleotide sequence corresponding to the SRC-UD target region. Sequencing reads were compared with the wild-type SRC reference sequence to identify and quantify individual variants. MutScan default parameters were used for variant identification and quantification. The SRC reference sequence used for the analysis was:

5′-
AGCAAGCCCAAGGATGCCAGCCAGCGGCGCCGCAGCCTGGAGCCCGCCGAG
AACGTGCACGGCGCTGGCGGGGGCGCTTTCCCCGCCTCGCAGACCCCCAGCA
AGCCAGCCTCGGCCGACGGCCACCGCGGCCCCAGCGCGGCCTTCGCCCCCGC
GGCCGCCGAGCCCAAGCTGTTCGGAGGCTTCAACTCCTCGGACACCGTCACC
TCCCCGCAGAGGGCGGGCCCGCTGGCCGGTGGAGTGACCACCTTT-3′.

### S5. Protein expression and purification

Heterologous protein expression was performed in E. coli using either Luria–Bertani (LB) medium for the production of non-isotopically labelled proteins or minimal M9 medium supplemented with $^{15}NH_4Cl$ (CortecNet) for the production of $^{15}N$-labelled proteins. For selective methyl labelling of methionine, 50 mg of L-methionine-(methyl-$^{13}C$) (Sigma-Aldrich, Ref. 299146) was additionally supplemented to the M9 minimal medium.

For protein expression in minimal M9 medium, a 100 mL LB preculture was grown overnight. The following day, cells were harvested by centrifugation at 1,000 × g and resuspended in 1 L of M9 minimal medium for the expression culture. Protein expression was induced upon reaching an optical density at 600 nm ($OD_{600}$) of 0.6–0.8.

The constructs encoding the SH4-UD-SH3 domains (USH3, residues 2–150), fused to an N-terminal $His_6$-SUMO tag, were cloned into a pET28b expression vector. The resulting plasmids were transformed into E. coli BL21 (DE3) Rosetta pLysS cells. Protein expression was induced with 0.5 mM IPTG and carried out overnight at 30 °C.

For the full-length SRC constructs, including the Unique domain deletion mutants (ΔN and ΔC), a pACYCDuet-1 expression vector was used. The $His_6$-SUMO-tagged SRC sequence was cloned into the first multiple cloning site (MCS1), while the gene encoding the Cdc37 co-chaperone was cloned into the second multiple cloning site (MCS2). Additionally, the gene encoding the GST-tagged YopH tyrosine phosphatase from Yersinia enterocolitica was cloned into a pGEX-4T-1 vector. Both plasmids were co-transformed into the methionine auxotrophic E. coli strain B834 (DE3). Protein expression was induced with 0.25 mM IPTG at 37 °C for 1 hour, followed by overnight incubation at 18 °C.

Following protein expression, cells were harvested by centrifugation at 4,000 × g for 25 min at 4 °C. The resulting cell pellets were resuspended in lysis buffer containing 50 mM Tris (pH 8.0) and 500 mM NaCl. For SRC purification, 2 mM DTT was additionally included in the lysis buffer. The protease inhibitors benzamidine and phenylmethylsulfonyl fluoride (PMSF) were added to a final concentration of 1 mM each. The resuspended cell pellets were subsequently frozen at −80 °C for storage prior to cell lysis.

For purification, frozen cell suspensions were thawed, and DNase I (5 mg/mL) and lysozyme (25 mg/mL, added at a 1:100 dilution) were added. Cells were disrupted by sonication, and the lysates were clarified by centrifugation at 20,000 × g for 30 min at 4 °C. The resulting supernatants were loaded onto Ni-NTA columns previously equilibrated with lysis buffer. The columns were washed with lysis buffer supplemented with 30 mM imidazole, and the target proteins were eluted using lysis buffer containing 400 mM imidazole.

To remove the $His_6$-SUMO purification tag, the eluted proteins were incubated with in-house-produced $His_6$-tagged Ulp1 (SUMO protease) for at least 1 h at room temperature.

For USH3, a reverse Ni-NTA purification step was performed following SUMO cleavage to remove the $His_6$-SUMO tag and $His_6$-Ulp1. The fractions containing the cleaved target protein were collected and pooled.

For full-length SRC, an anion-exchange chromatography step using a HiTrap Q column (Cytiva) was performed to separate cleaved SRC from $His_6$-Ulp1, $His_6$-SUMO and residual YopH phosphatase. Prior to loading onto the anion-exchange column, the cleavage reaction mixture was buffer-exchanged using a HiPrep 26/10 Desalting column (Cytiva) into the binding buffer (20 mM Tris, pH 8.0, 50 mM NaCl). Following sample loading, a linear salt gradient from 50 mM to 500 mM NaCl (100% buffer B) was applied over 30 min at a flow rate of 2 mL/min. Fractions containing SRC were collected and pooled.

Finally, the pooled fractions containing the target proteins were subjected to size-exclusion chromatography (SEC) using a HiLoad 16/90 Superdex 75 column equilibrated with the appropriate final buffer. This final purification step served both to further purify the proteins and to exchange them into the buffer required for subsequent experiments. When necessary, protein samples were concentrated using 10 kDa molecular-weight-cutoff Amicon® centrifugal concentrators (Sigma-Aldrich, Ref. UFC901024).

### S6. NMR spectroscopy

#### Backbone $^1H$–$^{15}N$ correlation experiments

For the USH3 construct (SH4-UD-SH3, residues 2–150), $^1H$–$^{15}N$ BEST-TROSY spectra were acquired at 15 °C. Under these conditions, signals corresponding to both the intrinsically disordered region (IDR) and the SH3 domain were observed and could be distinguished from one another. The sample was prepared in 50 mM sodium phosphate buffer (pH 7.0) containing 0.01% (w/v) $NaN_3$, 5% (v/v) $D_2O$ for the field-frequency lock and 10 µM 2,2-dimethyl-2-silapentane-5-sulfonate (DSS) as a chemical shift reference. Spectra were acquired on a Bruker Avance NEO 800 MHz spectrometer equipped with a proton-detection TCI cryoprobe.

For the full-length SRC kinase constructs (WT, ΔN and ΔC), $^1H$–$^{15}N$ BEST-TROSY spectra were acquired at 15 °C. Each construct was analysed at a concentration of 70 µM in 20 mM sodium phosphate buffer (pH 7.0), 100 mM NaCl, 0.01% (w/v) $NaN_3$ and 5% (v/v) $D_2O$, with 10 µM DSS as a chemical shift reference. Experiments were performed on a Bruker Avance III 600 MHz spectrometer equipped with a proton-detection TCI cryoprobe.

#### Methionine methyl $^1H$–$^{13}C$ correlation experiments

For the analysis of methionine methyl groups in the SRC constructs containing the kinase domain, $^1H$–$^{13}C$ correlation spectra were acquired using the SOFAST-methyl-TROSY pulse sequence [82]. Experiments were performed at 25 °C on a Bruker Avance III 600 MHz spectrometer equipped with a proton-detection TCI cryoprobe. The $^1H$ and $^{13}C$ transmitter frequency offsets were set to the water resonance and 14.5 ppm, respectively, with the latter optimised for methionine methyl resonances. Methyl proton resonances were selectively excited using a Pc9_4_90.1000 selective pulse centred at 1.5 ppm, with an excitation bandwidth of 3 ppm.

#### NMR data processing and analysis

NMR data processing was performed using TopSpin (Bruker), while spectral analysis was carried out using CcpNmr Analysis [83]. Combined $^1H$–$^{15}N$ chemical shift differences were calculated according to the following equation: $CSP = [(\Delta\delta H)^2 + (\Delta\delta N/ 5)^2]1/2$ (Equation 1) where $\Delta\delta H$ and $\Delta\delta N$ are the $^1H$ and $^{15}N$ chemical shift differences (in ppm) between the two spectra being compared, and the $^{15}N$ contribution is scaled by a factor of 0.2 to account for the different sensitivity of the two nuclei to their environment [84]. Individual differences exceeding the mean of all the differences measured in the relevant pair of spectra by more than five times their standard deviation ($\sigma$) were considered significant.

### S7. In vitro kinase assays

SRC kinase activity was measured using PhosphoSens® Technology (AssayQuant® Technologies Inc.). This assay enables the direct measurement of kinase catalytic activity through a peptide substrate that exhibits chelation-enhanced fluorescence (ChEF). The peptide contains an 8-hydroxyquinoline derivative (Sox) that, upon phosphorylation of a tyrosine residue and subsequent coordination with $Mg^{2+}$, produces an increase in fluorescence. The peptide sequence is optimised for SRC kinase activity (PhosphoSens® catalog number CSKS-AQT0104).

Prior to the activity measurements, each purified SRC kinase construct (WT, ΔN and ΔC) was activated by incubating 2 µM SRC in activation buffer containing 50 mM Tris (pH 8.0), 500 mM NaCl, 2 mM ATP, 20 mM $MgCl_2$ and 1 mM DTT for 25 min at 20 °C. Following activation, the kinase was diluted to 50 nM in assay buffer containing 50 mM HEPES (pH 7.5), 100 mM NaCl and 1 mM TCEP. This intermediate dilution was subsequently used to prepare the kinase reaction mixtures, resulting in a final SRC concentration of 5 nM.

Kinase activity measurements were performed in a Synergy H1 microplate reader using black 384-well Lumox® microplates (Sarstedt). Reactions were carried out at 30 °C, and fluorescence was monitored in kinetic mode at 1 min intervals for 60 min, using excitation and emission wavelengths of 360 nm and 492 nm, respectively.

The final reaction mixture contained 50 mM HEPES (pH 7.5), 100 mM NaCl, 1 mM ATP, 10 mM $MgCl_2$, 1 mM TCEP, 20 µM peptide substrate and 5 nM SRC kinase. All reactions were performed in triplicate to assess experimental variability. For activity measurements in the presence of eltrombopag, the compound was added to a final concentration of 1 µM, with a final DMSO concentration of 5% (v/v). Control reactions containing 5% (v/v) DMSO without eltrombopag were included to account for potential vehicle effects.

Fluorescence time-course data were analysed by nonlinear least-squares fitting using the SciPy library in Python. For each experimental condition, the mean fluorescence signal was calculated after subtraction of the corresponding no-enzyme control to correct for baseline fluorescence. The resulting time-course data were fitted to a single-exponential decay model: $y(t) = a \cdot e^{-bt} + c$ where (a), (b) and (c) are fitted parameters. Nonlinear fitting was performed using the curve_fit function from SciPy, with data points weighted according to the experimental standard deviation at each time point.

The initial velocity ($v_0$) was calculated analytically from the derivative of the fitted function at $t = 0$: $v_0 = y'(0) = -a \cdot b$

Uncertainties in the fitted parameters were estimated from the covariance matrix returned by the fitting procedure. The uncertainty in the initial velocity was subsequently calculated by standard error propagation, taking into account the variances of the fitted parameters (a) and (b), as well as their covariance.

### S8. Optogenetics and TIRF imaging

Optogenetic SRC constructs were generated by Gibson Assembly according to the manufacturer's instructions (New England Biolabs, NEB). Single-cell optogenetic experiments and TIRF imaging. MDCK epithelial cells were maintained as described above and transiently transfected with the indicated optogenetic SRC constructs (using Lipofectamine 2000 (Invitrogen), according to the manufacturer's instructions. Live-cell imaging was performed using an inverted motorized microscope (Zeiss Axiovert 200M) equipped with a Coolsnap HQ2 camera (Photometrics) and a 100× Plan-Apochromat oil-immersion objective (NA 1.46; Zeiss). Total internal reflection fluorescence (TIRF) illumination was performed using 488- and 561-nm diode-pumped solid-state lasers coupled to a Slider TIRF2 module (Zeiss). Cells were maintained at 37 °C using a heated microscope stage and a $CO_2$-controlled incubator (XL incubator, PeCon). Image acquisition and microscope control were performed using MetaMorph software (Universal Imaging). For quantification of OptoSRC and mutant relocalization, cells were imaged at 10-s intervals using sequential TIRF illumination at 488 and 561 nm, with constant exposure times, for up to 10 min. For analysis of invadosome formation, cells expressing OptoSRC or the indicated mutants were imaged at 30-s intervals under the same TIRF illumination conditions for up to 30 min. Image brightness and contrast were adjusted using ImageJ solely for visualization. Identical display settings were applied across the conditions being compared. Display adjustments were optimized based on the maximum fluorescence intensity observed in stimulated images and were not used for quantitative measurements.

Image analysis and quantification of OptoSRC relocalization. OptoSRC and mutant probe relocalization were quantified in individual cells using ImageJ. For each cell and time point, minimum and maximum fluorescence intensities were measured. The maximum fluorescence intensity, corresponding to the site of probe recruitment, was normalized to the minimum fluorescence intensity, used as an estimate of the local background signal. Recruitment was therefore expressed as the maximum-to-minimum fluorescence intensity ratio. This approach was used because relatively high and spatially heterogeneous background fluorescence made measurements based on mean cellular fluorescence unsuitable for quantifying localized probe recruitment. The maximum-to-minimum intensity ratio provides a relative measure of probe recruitment while minimizing the contribution of background fluorescence.

### S9. Quantitative real-time PCR (qPCR)

Thrombopoietin receptor (TPO-R, encoded by the MPL gene) mRNA expression was assessed by quantitative real-time PCR (qPCR). Total RNA was extracted from cultured cells and reverse-transcribed into cDNA. qPCR was performed using a LightCycler 480 Real-Time PCR System (Roche), with 10 ng of cDNA per reaction and 35 amplification cycles. The following human MPL-specific primers were used: forward, 5′-AGATTGCAGCCTTCTTGCCTGG-3′; reverse, 5′-TTGGCAATGTGGGTGGTACAGC-3′. MPL mRNA expression levels were normalized to those of the reference gene 36B4 (RPLP0) and expressed as fold changes relative to the indicated reference condition using the $2^{-}\Delta\Delta Ct$ method.

**A**

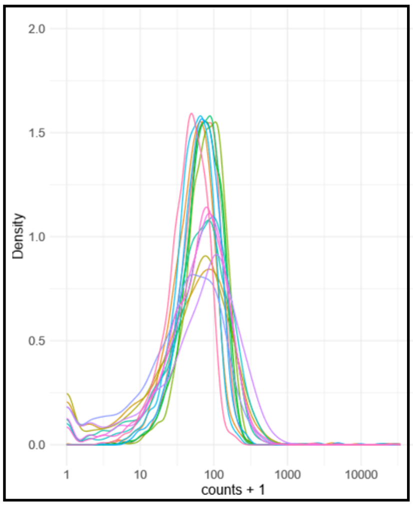


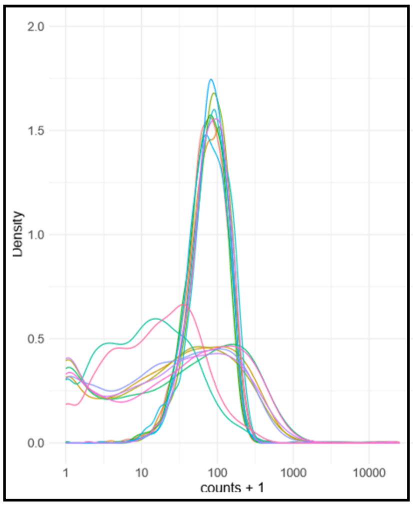


**B**

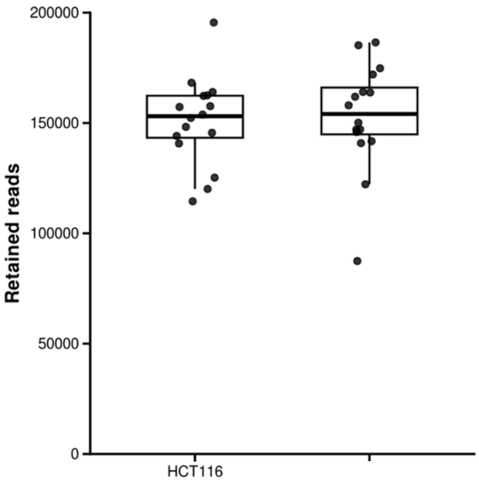


**C**

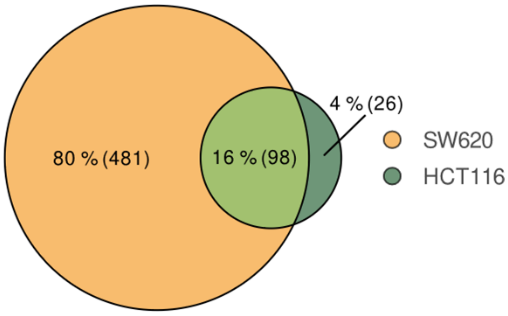


**Gain-of fonction**

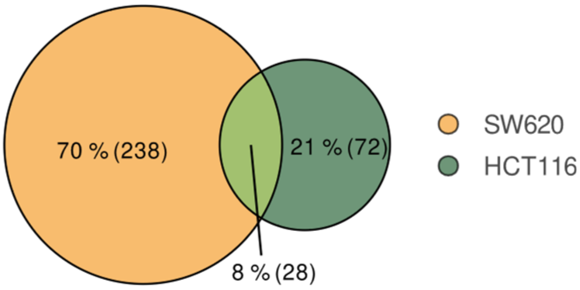


**loss-of fonction**

**Figure S1. Quality control and overlap of functional SRC-UD variants identified in CRC cells.** **(A)** Density distributions of sequencing read counts across individual samples following NGS of the SRC-UD mutant library in HCT116 (left) and SW620 (right) cells. **(B)** Number of retained sequencing reads per sample following NGS processing in HCT116 and SW620 cells. Each dot represents an individual sample (duplicate/experiment, n = 4 independent experiments). **(C)** Venn diagrams showing the overlap of gain-of-function (left) and loss-of-function (right) SRC-UD variants identified in SW620 and HCT116 cells. Numbers indicate the number of variants identified in each cell line and the number of shared variants. Percentages indicate the relative contribution of each cell line and the shared variants.

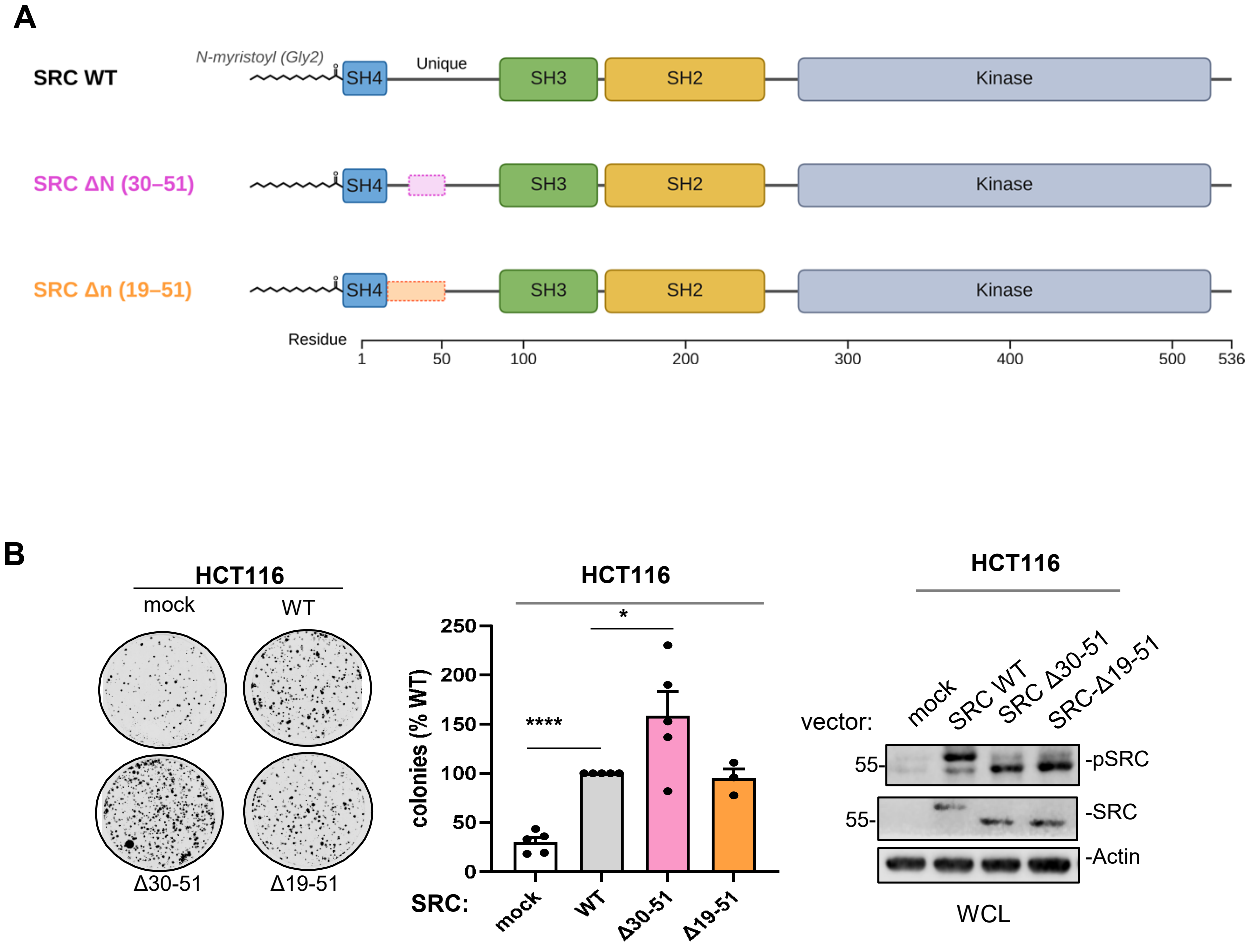


**Figure S2. Comparison of alternative N-terminal SRC-UD deletions. (A)** Schematic representation of full-length human SRC as in Figure 2A, comparing SRC WT (black) with the SRC ΔN (30–51) mutant (magenta) and the extended N-terminal deletion SRC Δn (19–51) (orange), which additionally removes the segment immediately following the SH4 domain. Dashed boxes mark the deleted regions, mapped onto the residue numbering of the WT sequence). **(B)** Effects of SRC-UD deletions on clonogenic growth in HCT116 cells. Representative colony formation assays, quantification of colony numbers relative to SRC-WT, and immunoblots showing SRC expression, SFK activation-loop phosphorylation (pSRC), and β-actin are presented (mean ± SEM, $n = 3–5$ independent experiments; unpaired two-tailed Student’s t-test). $*P < 0.05$, $****P < 0.0001$.

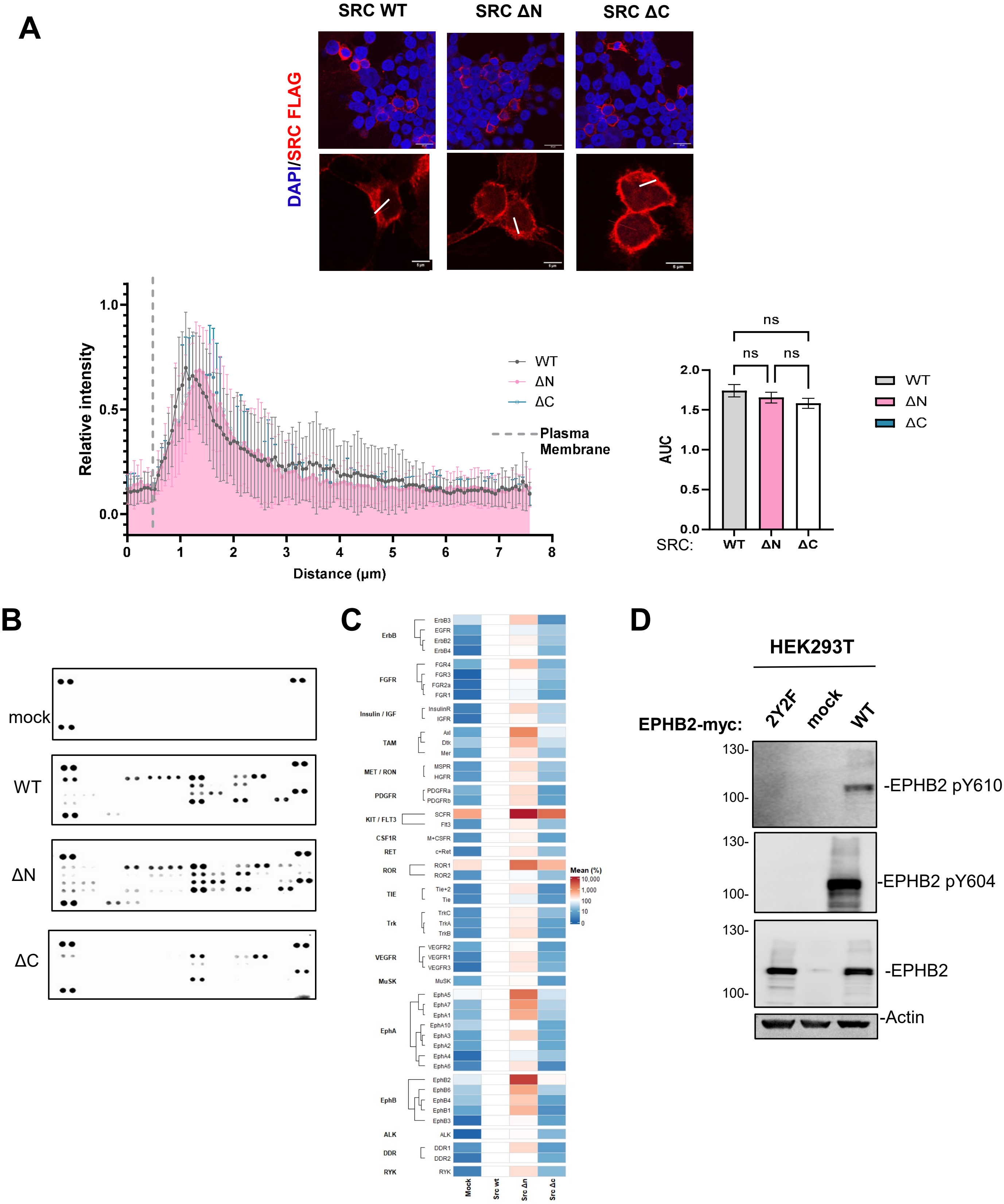


**Figure S3. SRC localization and RTK phosphorylation downstream of SRC-UD mutants. (A)** Subcellular localization of SRC-WT, SRC-ΔN, and SRC-ΔC in HEK293T cells. Representative confocal images showing FLAG-tagged SRC (red) and DAPI-stained nuclei (blue), together with fluorescence intensity profiles across the plasma membrane and quantification of membrane-associated fluorescence by area under the curve (AUC), are shown. Fluorescence intensity profiles were obtained as in methods section (mean ± SEM, 10–15 images per experiment, $n = 3$ independent experiments; unpaired two-tailed Student’s t-test). **(B)** Representative phospho-RTK array membranes from HEK293T cells expressing mock, SRC-WT, SRC-ΔN, or SRC-ΔC. (C) Heatmap showing normalized phospho-RTK array signals for the indicated SRC constructs (mean of $n = 3$ independent experiments). (D) Immunoblot analysis of EPHB2 phosphorylation in HEK293T cells expressing EPHB2-WT or the Y604F/Y610F double mutant (2Y2F), using phospho-EPHA2 antibodies cross-reacting with the corresponding EPHB2 phosphorylation sites. Total EPHB2 and β-actin are also shown. ns, not significant.

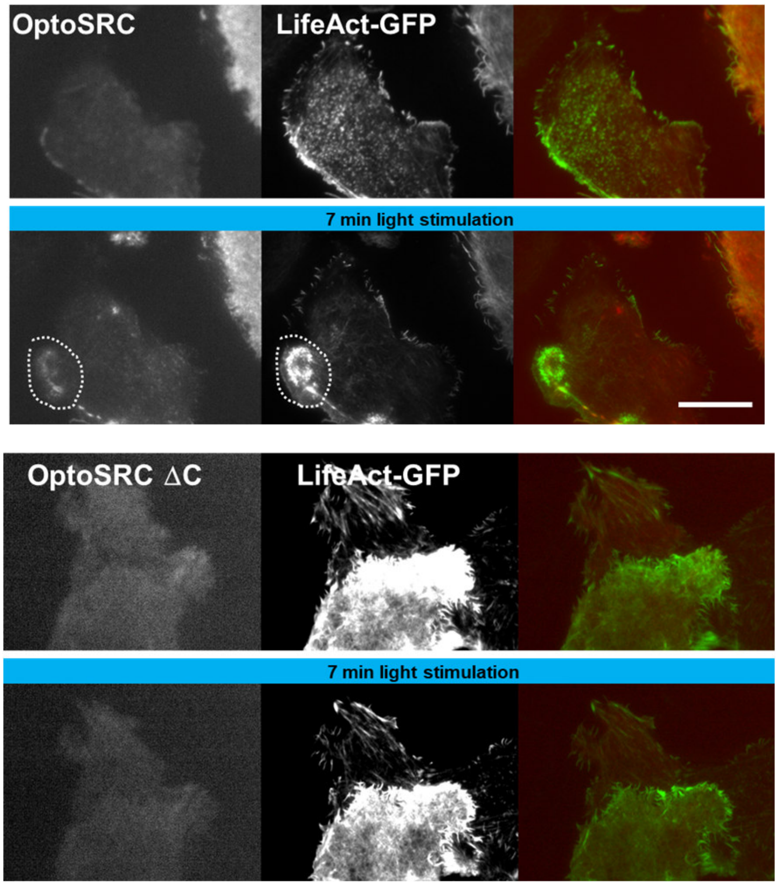


**Figure S4. Additional optogenetic analysis of SRC-UD deletion mutants.** Representative TIRF images illustrating the recruitment of OptoSRC-WT and OptoSRC-ΔC to adhesion-associated structures in MDCK cells following 7 min of blue-light stimulation. LifeAct-GFP was used to visualize the actin cytoskeleton. The merged images illustrate the relationship between OptoSRC recruitment and actin-rich adhesion structures.

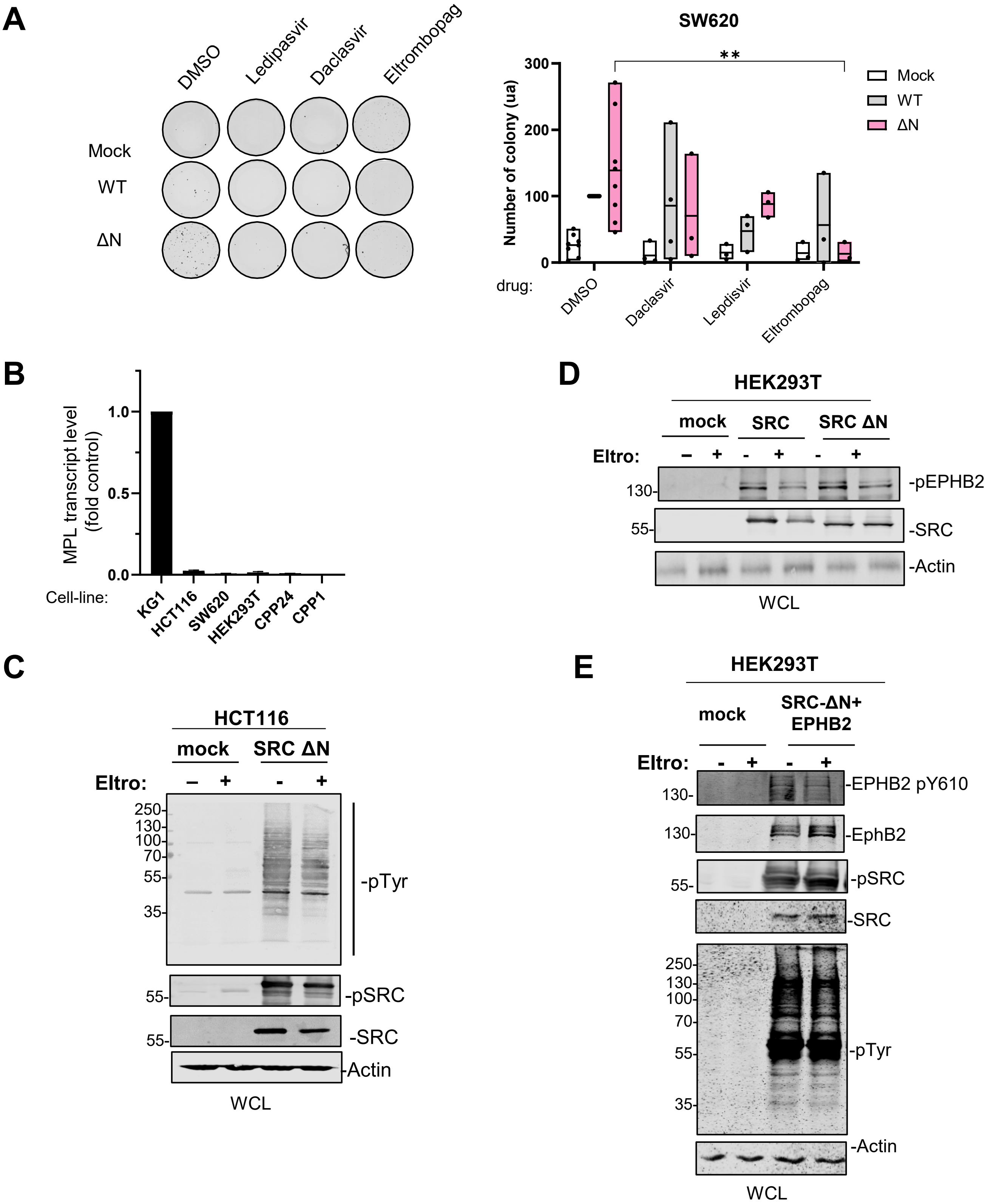



**Figure S5. Effects of SRC-UD-targeting compounds on clonogenic growth and SRC-dependent signaling.** **(A)** Effects of daclatasvir, ledipasvir and eltrombopag on clonogenic growth of SW620 cells expressing mock, SRC-WT or SRC-ΔN. Representative colony formation assays and quantification of colony numbers are shown (Mean ± SEM n>=3 independent experiments; **$p < 0.01$, t-test). **(B)** RT-qPCR analysis of MPL/TPO-R mRNA expression in the indicated CRC cell models. **(C)** Effects of eltrombopag on global tyrosine phosphorylation and SRC signaling in HCT116 cells expressing mock or SRC-ΔN. Whole-cell lysates were immunoblotted for phosphotyrosine (pTyr), phosphorylated SFKs (pSFK), total SRC and β-actin. **(D)** Effects of eltrombopag on EPHB2 phosphorylation in HEK293T cells expressing mock, SRC or SRC-ΔN. Whole-cell lysates were immunoblotted for phosphorylated EPHB2, total SRC and β-actin. **(E)** Effects of eltrombopag on SRC-dependent EPHB2 phosphorylation in HEK293T cells expressing the indicated constructs. Immunoblot analysis of phosphorylated EPHB2 at Y610 and Y604, total EPHB2, phosphorylated SFKs, total SRC, global tyrosine phosphorylation and β-actin.

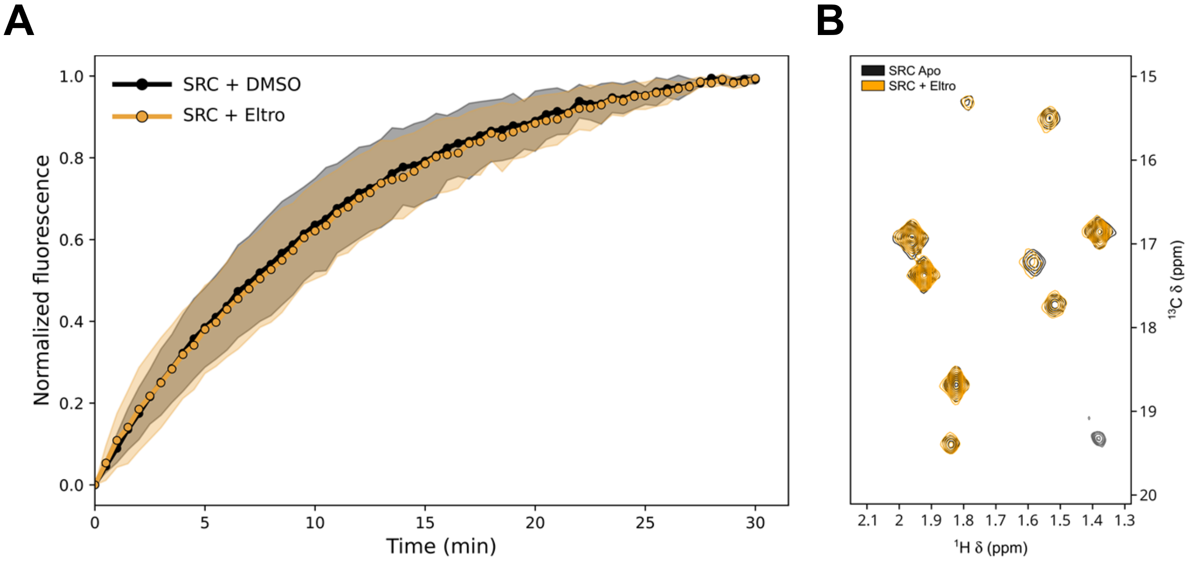


**Figure S6. Eltrombopag does not affect SRC catalytic activity or the conformation of the folded kinase core.** **(A)** In vitro kinase progress curves for full-length SRC in the presence of 1 µM eltrombopag (orange) or of vehicle alone (5% (v/v) DMSO, black), measured with the PhosphoSens ChEF peptide assay (5 nM SRC, 20 µM peptide, 1 mM ATP, 30 °C, 30 min). Each replicate was baseline-corrected to its value at $t = 0$ and normalized to its own maximum; points are the mean of three replicate reactions and shaded areas represent ± 1 SD. **(B)** Overlay of $^{1}H$–$^{13}C$ SOFAST-methyl-TROSY spectra of $^{13}C$-methyl-methionine-labelled full-length SRC in the apo state (black) and in the presence of eltrombopag (orange), acquired at 25 °C on a 600 MHz spectrometer. The signals in gray fall in the alanine Cβ methyl region and corresponds to natural-abundance $^{13}C$ alanine methyl groups of the intrinsically disordered SH4-Unique region.

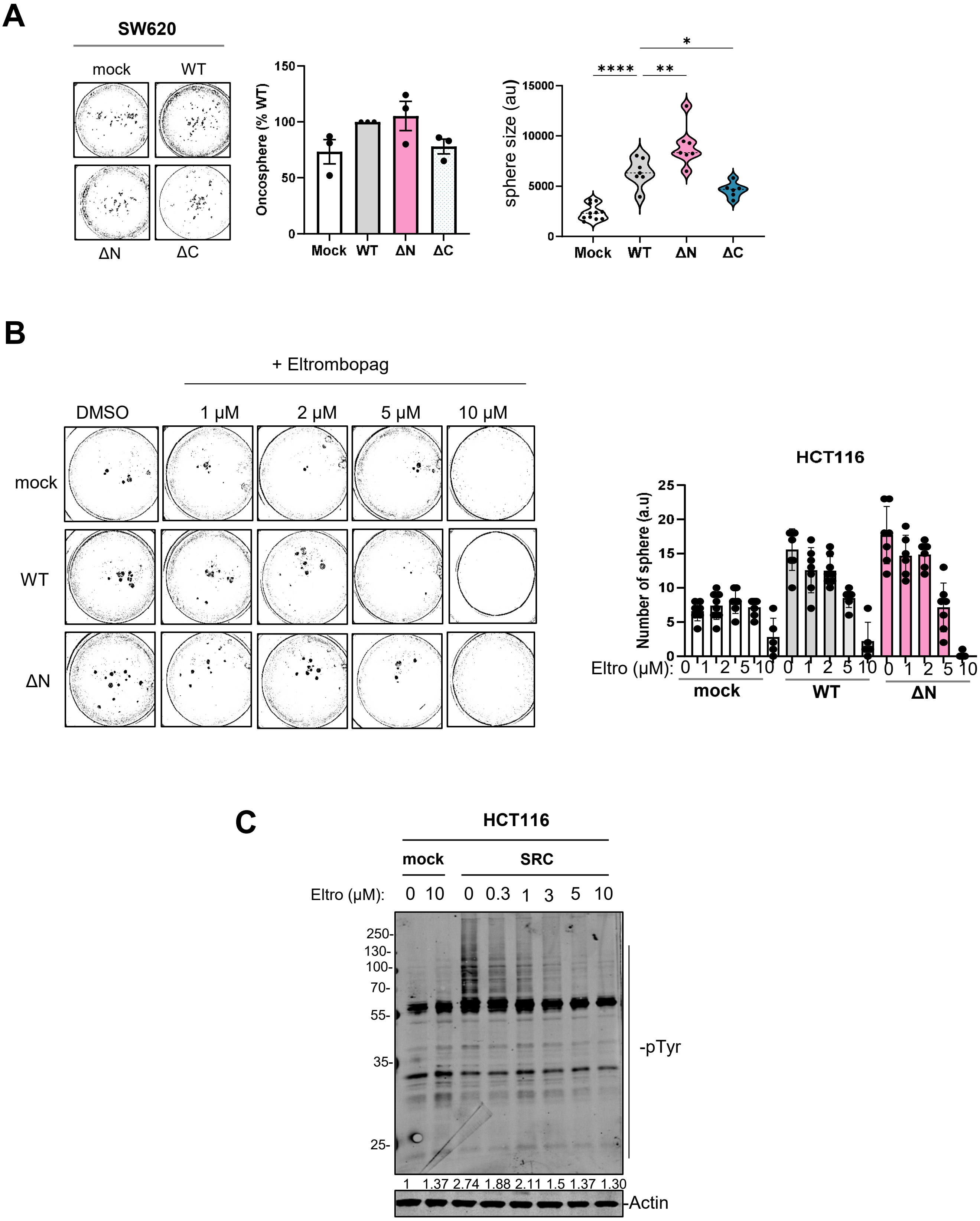


**Figure S7. Additional characterization of SRC-UD-dependent colonosphere formation and eltrombopag activity. (A)** Effects of SRC-UD deletions on colonosphere formation in SW620 cells expressing mock, SRC-WT, SRC-ΔN or SRC-ΔC. Representative images and quantification of colonosphere number (middle panel) and size (right panel) are shown. Violin plots show individual colonosphere size measurements (a.u.) (Mean ± SEM ($n \geq 3$ independent experiments); Student’s t-test ($*p < 0.05$, $**p < 0.01$, $****p < 0.0001$).Two-tailed unpaired Student’s t-test ($*p < 0.05$, $**p < 0.01$, $****p < 0.0001$). **(B)** Dose-dependent effects of eltrombopag on colonosphere formation in HCT116 cells expressing mock, SRC-WT or SRC-ΔN. **(C)** Dose-dependent effects of eltrombopag on SRC-dependent global protein tyrosine phosphorylation in HCT116 cells expressing mock or SRC. Whole-cell lysates were immunoblotted for phosphotyrosine (pTyr) and β-actin.

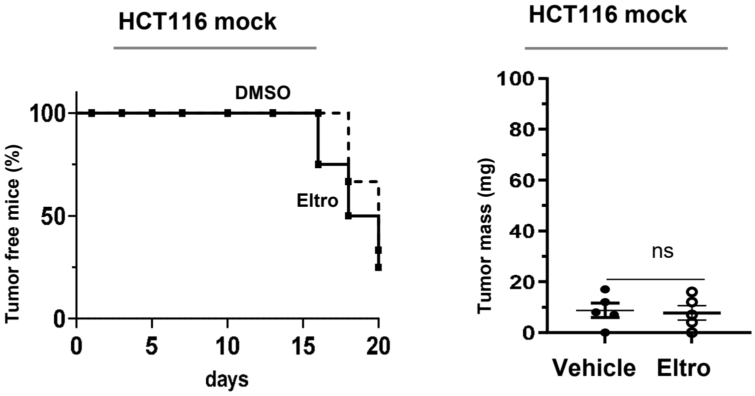


**Figure S8. Additional control analysis of eltrombopag effects on tumor initiation by mock-transduced HCT116 cells.** Tumor incidence and tumor mass following subcutaneous inoculation of mock-transduced HCT116 cells pretreated with vehicle or eltrombopag. Kaplan–Meier analysis of tumor-free survival and quantification of tumor mass are presented to assess whether eltrombopag affects tumor initiation independently of SRC-ΔN expression.
