## supplementary data 2 for "An intrinsically disordered molecular switch controls SRC self-association, oncogenic signaling, and therapeutic vulnerability"

### Figure 1B

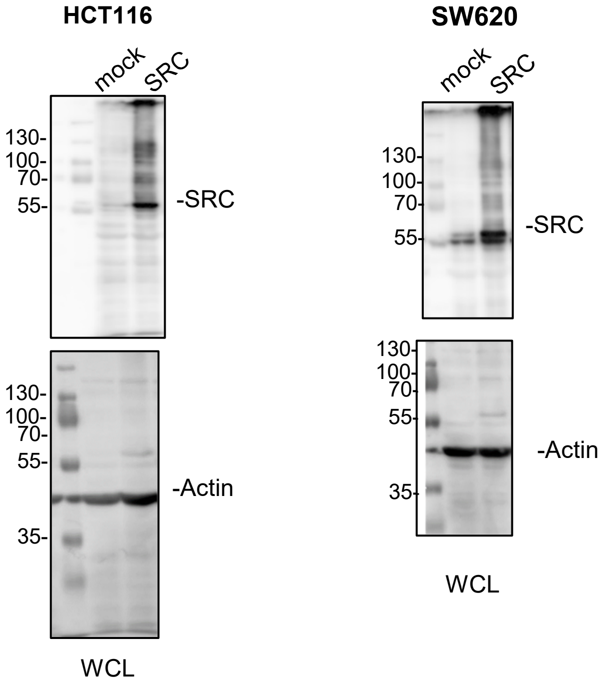



### Figure 2D

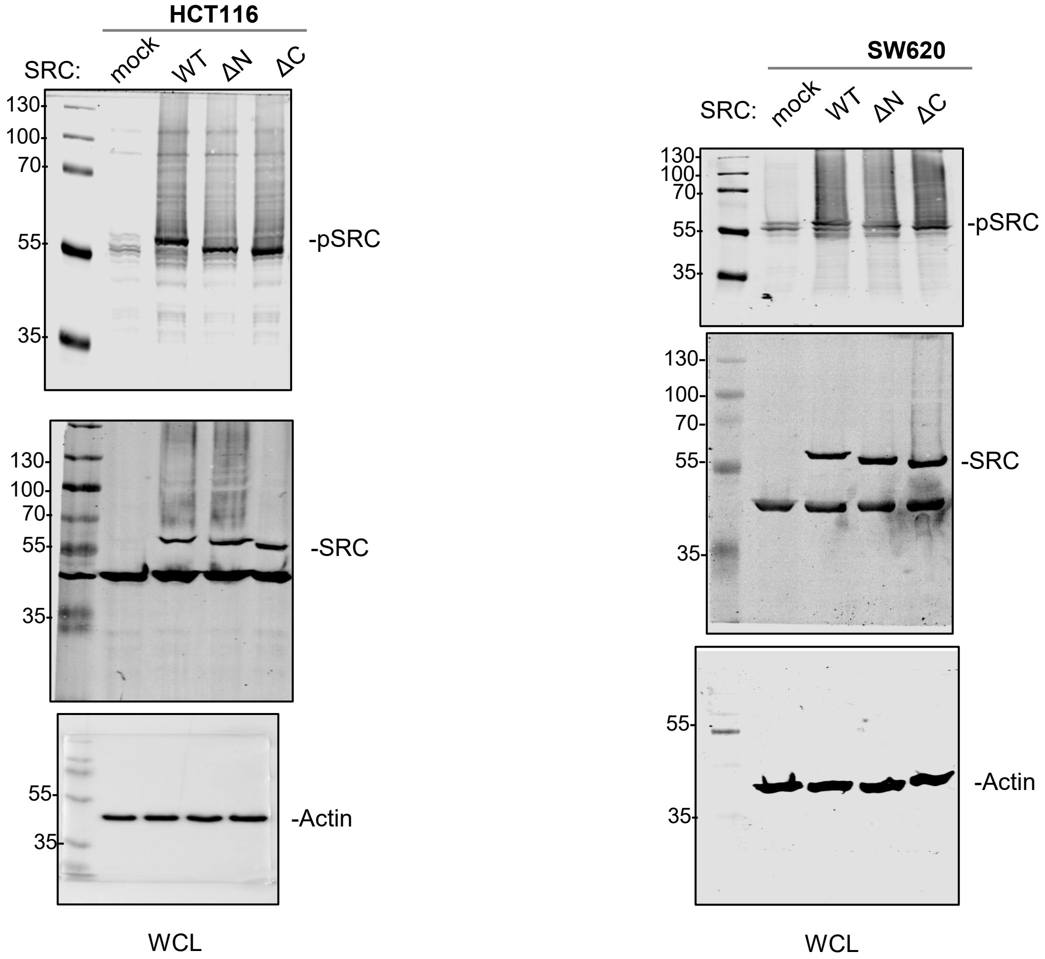

### Figure 4A

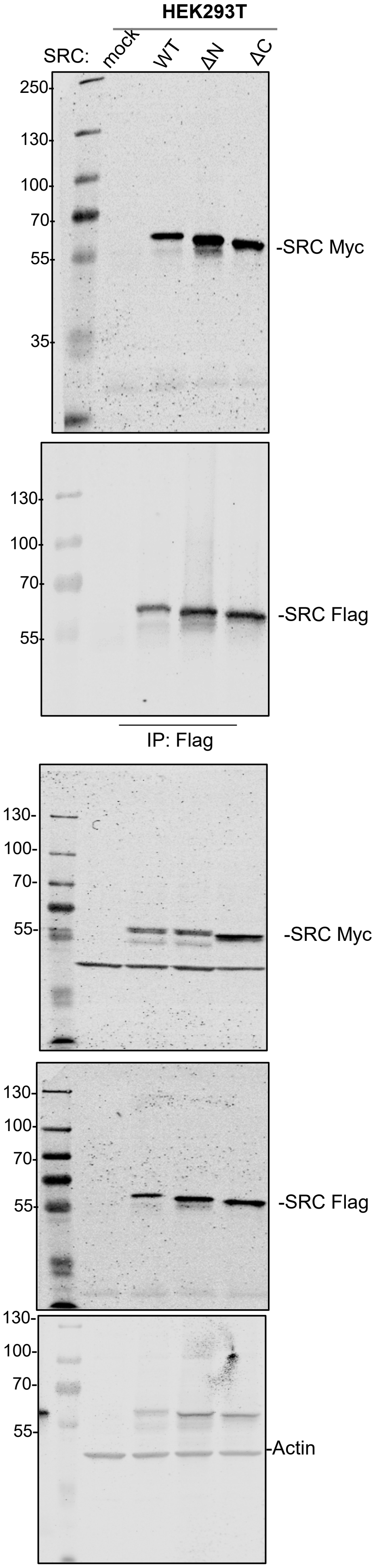


### Figure 4B

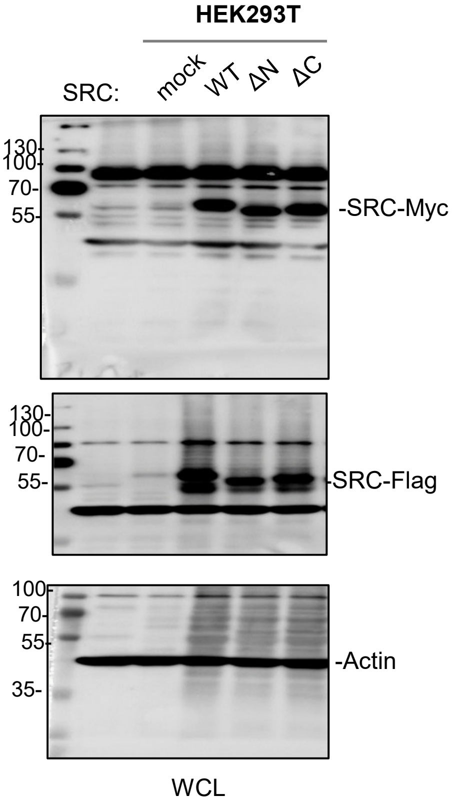

### Figure 4C

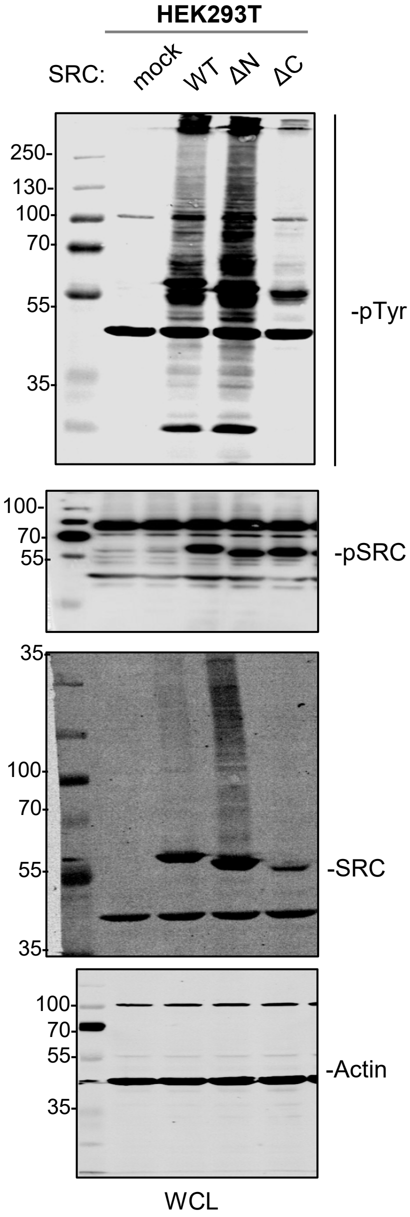


### Figure 4E

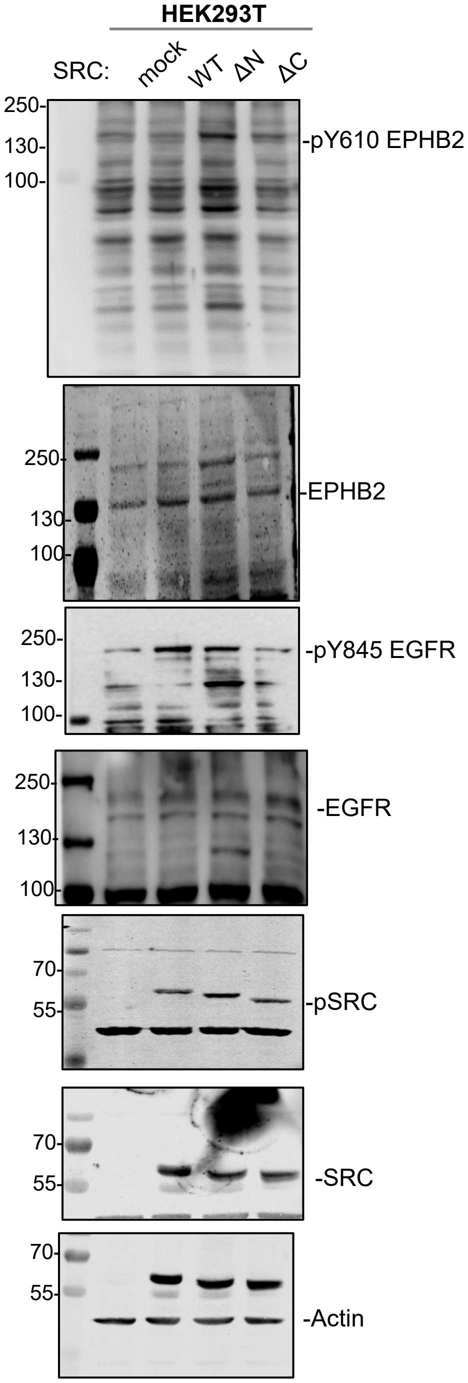

### Figure 6C

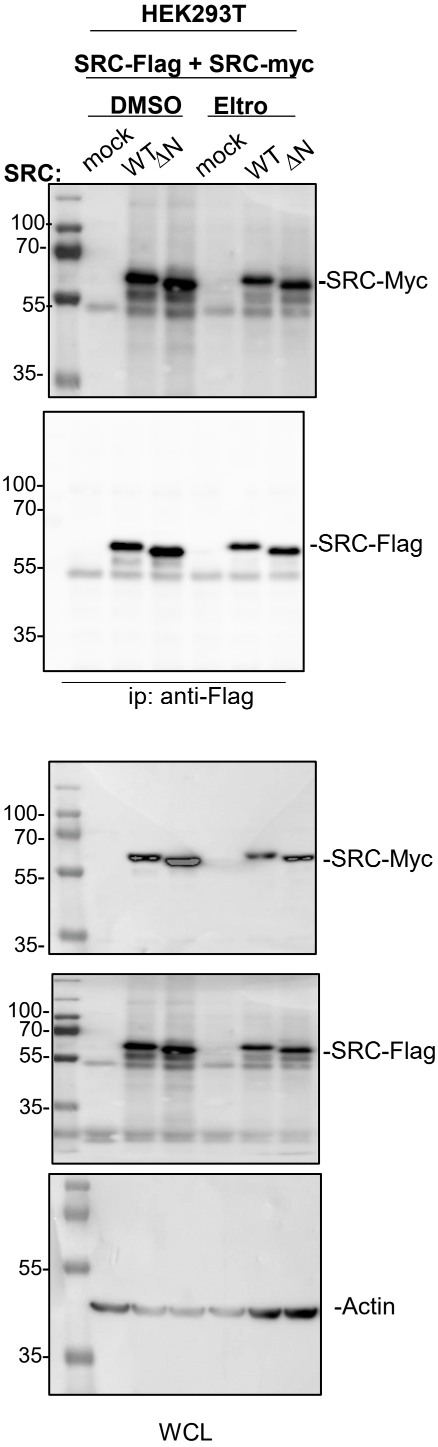


### Figure 6D

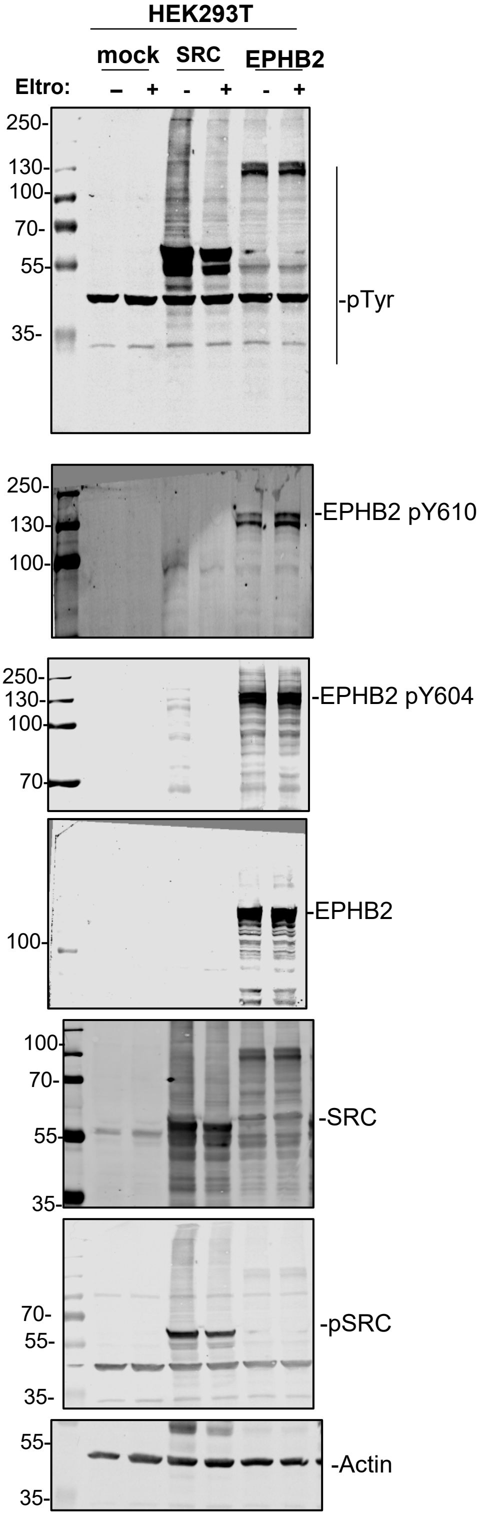

### Figure 8C

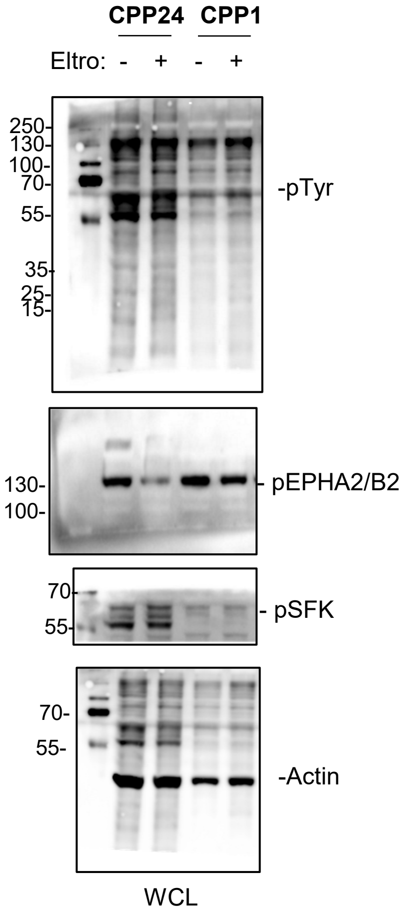

CPP24
CPP1
Eltro: - + - +
250-
130-
100-
70-
55-
35-
25-
15-
-pTyr
130-
100-
- pEPHA2/B2
70-
55-
- pSFK
70-
55-
-Actin
WCL

### Figure S2B

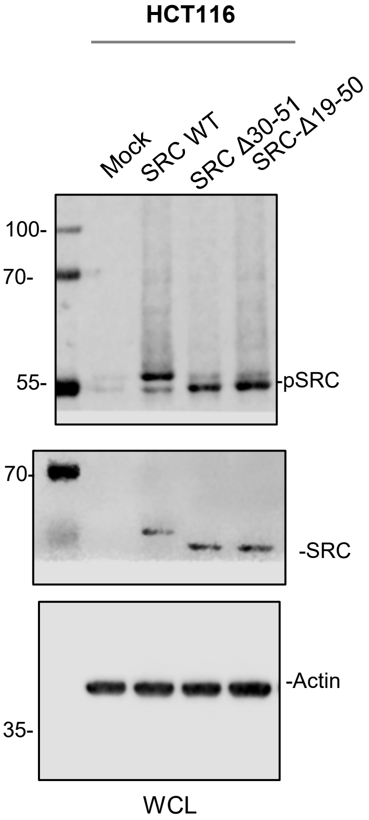

HCT116
Mock
SRC WT
SRC Δ30-51
SRC-Δ19-50
100-
70-
55-
-pSRC
70-
-SRC
-Actin
35-
WCL

### Figure S3D

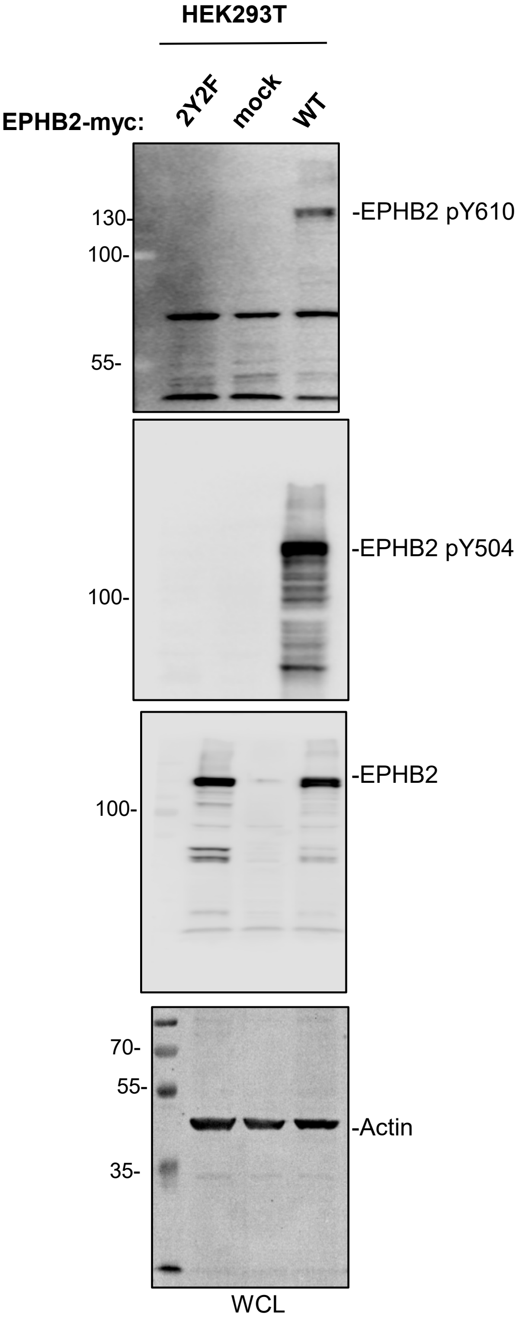

HEK293T
EPHB2-myc:
2Y2F
mock
WT
130-
100-
55-
-EPHB2 pY610
100-
-EPHB2 pY504
100-
-EPHB2
70-
55-
35-
-Actin
WCL

#### Figure S5B

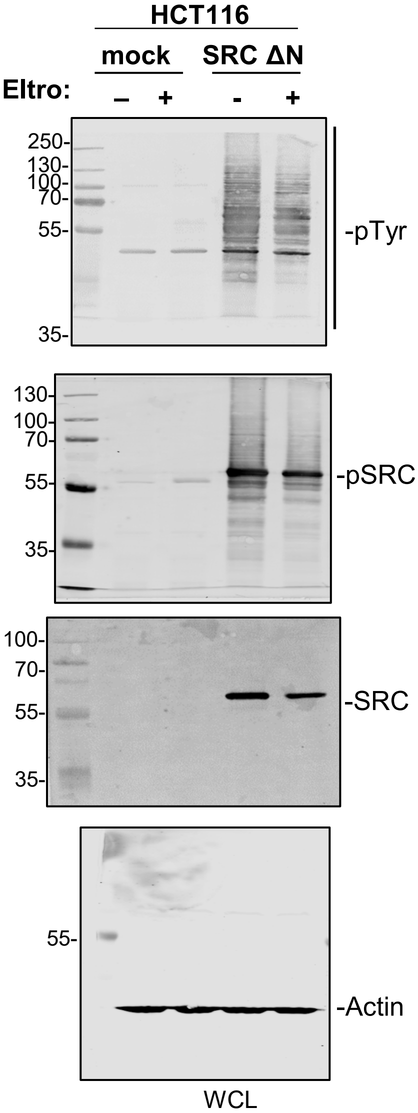


#### Figure S5C

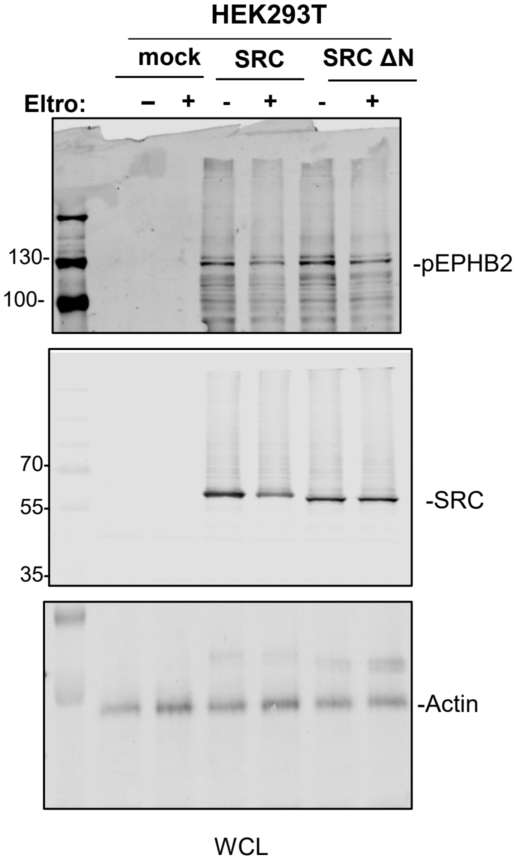


#### Figure S5D

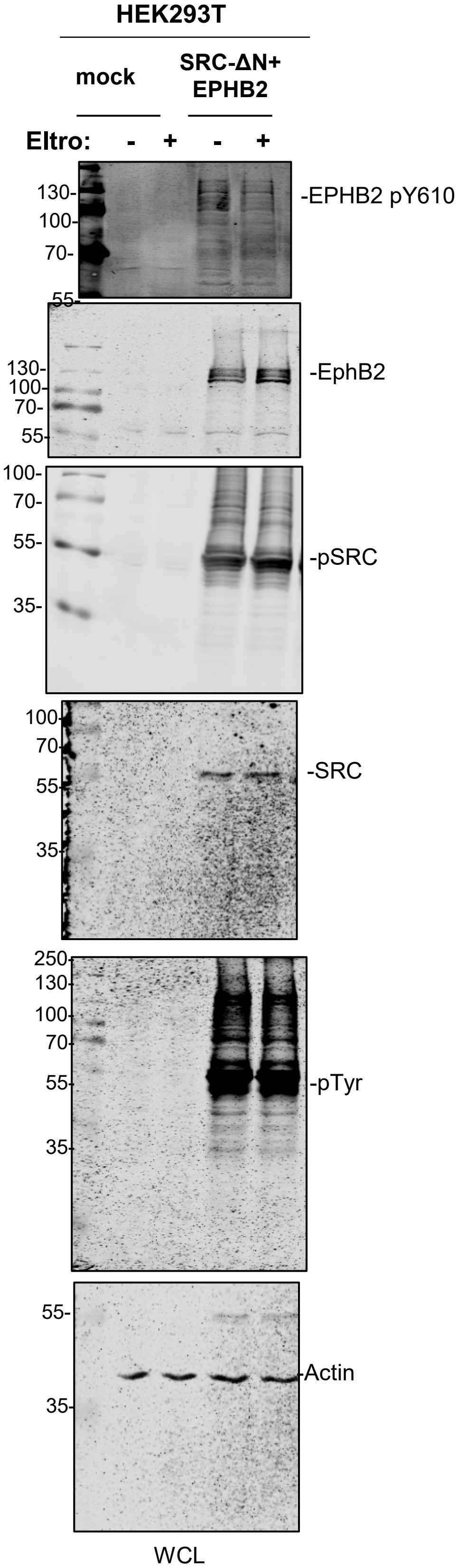

### Figure S7D

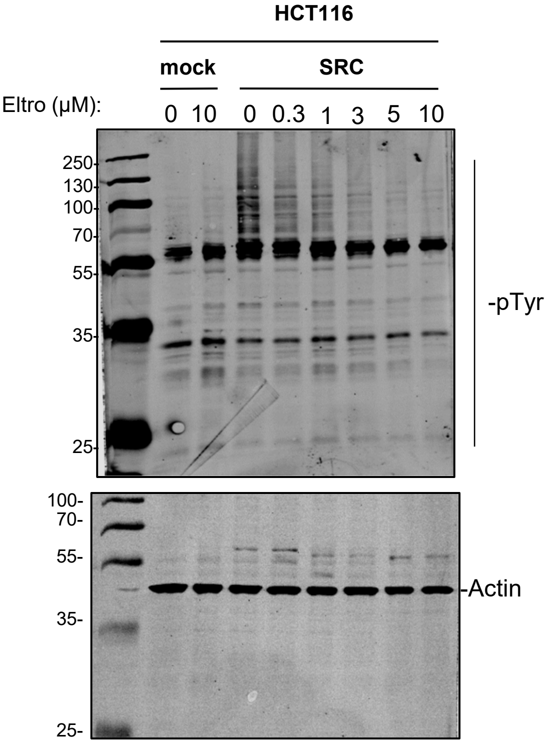


HCT116
mock
SRC
Eltro (µM):
0 10 0 0.3 1 3 5 10
250-
130-
100-
70-
55-
35-
25-
-pTyr
100-
70-
55-
35-
25-
-Actin
